# A single LIM domain is sufficient for strain-selective binding of zyxin to F-actin

**DOI:** 10.64898/2026.11.25.769192

**Authors:** Kashmeera D. Baboolall, Cristian Suarez, Darren J. Liu, Aaron R. Dinner, David R. Kovar, Margaret L. Gardel

## Abstract

Cells sense mechanical cues through force-dependent changes in protein binding and activity, and the actin cytoskeleton is a central conduit for these forces. Zyxin and other LIM (Lin-11, Isl-1, Mec-3) domain proteins accumulate on strained F-actin through their LIM containing region (LCR), a process we term strain-selective binding. In cells, zyxin’s LCR, which contains three tandem LIM domains, is necessary and sufficient for its force-dependent actin cytoskeleton localization, but the minimal unit required for strain-selective binding, in both the number of zyxin molecules and the number of LIM domains, is unknown. Here, we use an in vitro contractile network assay and multi-color TIRF microscopy to quantify the binding of full-length zyxin and LCR truncations to actomyosin bundles. Myosin II-dependent perturbations of F-actin bundles increase zyxin binding ∼14-fold. Zyxin binds as clusters of 2–3 molecules with a median lifetime of ∼80 s, independent of the number of molecules per cluster. The zyxin binding density is also independent of the number of actin filaments in a bundle. Each of zyxin’s three LIM domains alone is sufficient for myosin-dependent binding, with binding density and lifetime similar to those of full-length zyxin. The LIM domains differ in their tendency to cluster, which structure predictions suggest arises from hydrophobic LIM–LIM interfaces. Together, these data show that a single LIM domain is the minimal unit required for strain-selective binding of zyxin to F-actin. Zyxin binds rare, myosin-generated sites on actin filaments as clusters of 2–3 molecules, but neither clustering nor tandem LIM domains are required for this binding in vitro.

**SIGNIFICANCE:** Cells sense mechanical forces in part through load-dependent modulations in protein binding. Zyxin, a LIM domain protein that is central to actin cytoskeletal integrity, is a prominent example, but what is minimally required for this strain-selective binding has been unclear. Using purified proteins in a reconstituted contractile network, we show that a single LIM domain is the minimal unit required for strain-selective binding of zyxin to F-actin. Zyxin binds sparse, myosin-perturbed sites along F-actin bundles as clusters of 2-3 molecules, but neither clustering nor tandem LIM domains are required for this binding. These findings provide a framework for understanding how the many LIM proteins in mechanotransduction pathways read the mechanical state of the actin cytoskeleton.

## INTRODUCTION

Cells are subject to a wide range of mechanical stimuli, including changes in matrix stiffness, shear stress, and internally generated contractile forces, that regulate essential processes such as cell migration, division, and morphogenesis (1). Mechanotransduction pathways couple these mechanical cues to the biochemical circuitry of the cell through force-sensitive materials within the cytoskeleton. The actin cytoskeleton is a central conduit for both transmitting and sensing these forces (2). Its architecture and mechanics determine how forces are distributed down to the molecular scale, where force sensing arises from force-dependent changes in protein binding affinity or enzymatic activity (3). In adherent cells, for instance, contractile stress fibers transmit myosin-generated forces via F-actin bundles to the extracellular matrix through focal adhesions. Stress fibers are continuously assembled, remodeled, and repaired to maintain mechanical homeostasis (4). Force fluctuations can result in stress fiber failure, where the stress fiber locally elongates and thins to form a stress fiber strain site (SFSS), which rapidly recruits the LIM protein zyxin to initiate repair (5–8). Dissecting how cellular-scale forces are converted into such molecular events remains a central challenge in understanding how the actin cytoskeleton is regulated to control physiological processes.

An emerging concept is that the actin filament itself is a mechanosensor: under mechanical load, it adopts distinct conformations that alter the affinities of actin-binding proteins (9, 10), a process we term strain-selective binding. The activities of several actin-binding proteins are known to be regulated by such F-actin conformations. Filament curvature promotes Arp2/3 complex binding and daughter branch formation (11, 12), F-actin tension and torsion alter cofilin binding and severing (13, 14), and alpha-catenin recognizes a supercoiled conformation of F-actin induced by myosin motors (10). Because actin filaments twist as they bend, strain is not distributed uniformly along a filament (15, 16). Molecular dynamics simulations suggest that tension can produce rare, localized defects, or cracks, in which the D-loop binding interface between adjacent monomers along a single actin protofilament ruptures (17). In turn, these cracks expose new binding interfaces on the actin filament (17). Such strain-induced conformations have not been observed directly, possibly because they are rare and transient. However, other cytoskeletal polymers, including intermediate filaments and microtubules, also show force- or damage-induced changes in structure and protein binding (18, 19). Together, these observations suggest that information about the mechanical state of the cell may be stored in actin filament conformations and read by strain-selective actin-binding proteins.

LIM (Lin-11, Isl-1, Mec-3) domain proteins appear throughout mechanotransduction pathways (20–22). Each LIM domain is a dual zinc finger consisting of ∼60 amino acids, and many LIM proteins contain several LIM domains in tandem, separated by short linkers, which together form the LIM-containing region (LCR). Of the 70 human LIM proteins, about a quarter localize to the actin cytoskeleton in a force-selective manner (7, 23). LCRs that have force-sensitive localization typically contain three or more LIM domains separated by linkers of 7–8 residues (7). The best-studied example is zyxin, which accumulates rapidly at SFSSs and recruits VASP and alpha-actinin to facilitate stress fiber repair (5, 8, 24). Zyxin’s LCR contains three tandem LIM domains and is necessary and sufficient for this force-dependent localization to the actin cytoskeleton (6, 8). Recently, two LIM proteins were shown to bind force-bearing keratin filaments (25). Strain-selective binding through the LCR is therefore a conserved property across numerous LIM proteins, but how LCRs recognize strained F-actin is not known.

Most work to dissect this process has relied on cell-based studies that mechanically perturb the actin cytoskeleton and image the potential recruitment of LIM proteins or LCRs. These studies show that strain-selective binding cannot be predicted from sequence alone. Outside the conserved residues that coordinate zinc, LIM domain sequences are highly variable: zyxin’s LIM 2 and LIM 3 share only 33% and 26% sequence identity with its LIM 1, and LIM domains from LCRs that do and do not localize to SFSSs share similar identity with zyxin LIM 1 (30% and 28%, respectively) (7). Instead, binding has been linked to two features. First, a conserved phenylalanine or tyrosine in each LIM domain is required for strain-selective binding of zyxin, HIC5 and FHL3 (23). Second, force-dependent localization of zyxin requires three LIM domains in tandem to localize to SFSSs (6, 7). Because single zyxin LIM domains do not localize to SFSSs, it was proposed that each LIM domain binds strained F-actin weakly and that tandem domains spaced by short linkers add avidity (7, 21). However, more recent work has shown that a single LIM domain of testin is sufficient for SFSS recruitment (26). Furthermore, delineating these mechanisms in cell-based assays has severe limitations. While cell-based assays allow rapid screening, they cannot separate direct binding to F-actin from recruitment through adaptor proteins or from competition with more abundant actin-binding proteins. Thus, the minimal requirements for strain-selective binding of LIM proteins remain unknown.

In vitro reconstitution has established that actin filaments under tension or compression are sufficient for strain-selective LCR binding, without other cellular factors (7, 23). In a modified gliding filament assay in which myosin V and myosin VI motors pull single actin filaments in opposite directions, zyxin, FHL3, and HIC5 bind tensed filaments as micrometer-sized patches and dissociate when the filaments break (23, 24). In F-actin bundle networks crosslinked by alpha-actinin, myosin II-mediated contraction recruits the LCRs of zyxin and fission yeast paxillin (Pxl1) to stressed regions of bundles, and the Pxl1 LCR also accumulates in compressed actomyosin asters (7). The zyxin LCR also binds branched F-actin networks assembled by the Arp2/3 complex on beads, where polymerization forces deform actin filaments (7). Together, these studies show that tensile and compressive stresses on F-actin, generated by motors or by polymerization, create sites recognized by LCRs. However, the minimal requirements for LCR binding are still not clear. Thus, fundamental strain-selective binding properties remain unknown such as whether full-length zyxin binds strained F-actin bundles as single molecules, small clusters, or large assemblies, the association lifetime, and how many of its three LIM domains are required for this binding.

Here, we use a reconstituted contractile network assay with a synthetic PEG-LifeAct crosslinker and multi-color TIRF microscopy to quantify the binding of full-length zyxin and LCR truncations to actomyosin bundles. We find that myosin II-induced perturbations increases zyxin binding to F-actin bundles ∼14-fold. Zyxin binds as clusters of 2 to 3 molecules with a median lifetime of ∼80 s, independent of the number of filaments in the bundle and of the number of molecules per cluster. Each of zyxin’s three LIM domains alone is sufficient for myosin-dependent binding, with binding density and lifetime similar to those of full-length zyxin, and the LIM domains differ in their tendency to cluster. From these data, we propose that a single LIM domain is the minimal unit required for strain-selective binding of zyxin to F-actin, and that zyxin binds rare, myosin-generated sites on actin filaments as clusters of 2–3 molecules, without requiring larger clustering or tandem LIM domains.

## RESULTS

### Myosin II increases the binding of zyxin puncta to F-actin bundles

To determine how full-length zyxin (Fig. 1A) binds actomyosin bundles, we adapted the in vitro contractile network assay we previously developed to study purified LCRs (7). Because zyxin binds the canonical crosslinker alpha-actinin directly (27), we instead bundled F-actin with a synthetic PEG-LifeAct crosslinker in which two LifeAct peptides are conjugated to the ends of a 7 kDa PEG polymer (28). This crosslinker has a contour length of ∼45 nm, similar to that of alpha-actinin and filamin (29). We polymerized 3 µM Alexa488-labeled G-actin (10% labeled) in the presence of 1.3 µM PEG-LifeAct and 100 nM Halo-TMR-labeled zyxin (Fig. 1B, left) and imaged by TIRF microscopy at one frame every 2 s, five-fold faster than in our previous work (7). Over 15–20 min, F-actin bundles of variable thickness formed and merged into an interconnected network (28).

**Figure 1.**
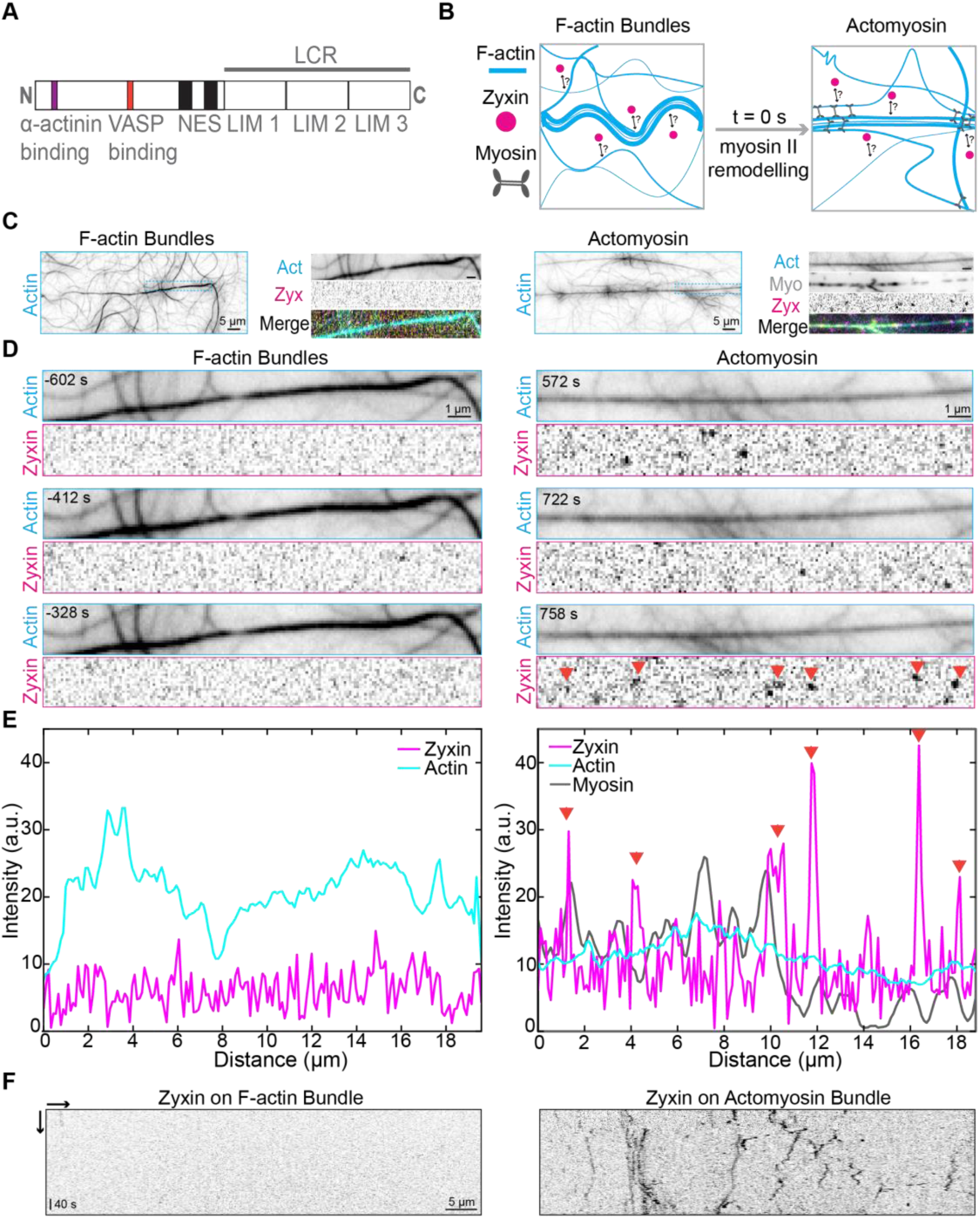
Full length zyxin localizes to actomyosin bundles in an in-vitro contractile network reconstitution assay. (A) Domain organization of human zyxin (VASP = vasodilator-stimulated phosphoprotein, NES = nuclear export signal, LIM = LIN-11, Isl-1, MEC-3, LCR = LIM containing region). (B) Schematic of the experimental set-up for the contractile network reconstitution assay. (left) Alexa-488 labeled actin filaments were polymerized and bundled with artificial PEG-LifeAct crosslinkers in the presence of TMR-Halo labeled full length zyxin. (right) Contraction mix consisting of preassembled Alexa-647 labeled myosin II minifilaments, G-actin, PEG-LifeAct crosslinkers and full length zyxin was flowed into the reaction chamber. (C) Representative fluorescent images of a field of F-actin bundles before (F-actin bundles, left) and after the addition of myosin (actomyosin bundles, right). Scale bar, 5 µm (Side) Fluorescent images of F-actin (Act), myosin (Myo) and zyxin (Zyx) of a representative F-actin (left) / actomyosin bundle (right) along with the merged channel with actin (cyan), zyxin (magenta) and myosin (yellow). Scale bar, 1 µm. (D) Timelapse fluorescent images of F-actin and zyxin for the bundles highlighted in (C) at three different timepoints. Orange arrowheads indicate zyxin associated with the actomyosin bundle (bottom, left). Scale bar, 1 µm. (E) Plots of the fluorescent intensities of actin (cyan), zyxin (magenta) and myosin (grey) from a linescan across the last timepoint of the F-actin and actomyosin bundles shown in (D). (F) Kymographs of the zyxin fluorescence over time along the F-actin and actomyosin bundles as shown in (C). Vertical scale bar, 40 s. Horizontal scale bar, 5 µm.

In the absence of myosin, zyxin puncta are visible in solution but rarely bind F-actin bundles (Fig. 1C–D, left; Movie S1). Along F-actin bundles, the zyxin intensity fluctuates around the background intensity with no distinct maxima (Fig. 1E, left). To quantify binding over time, we generated kymographs of zyxin fluorescence along the bundles (Fig. 1F, left). Over 400 s, we observe only one binding event along 69 µm of bundle which lasted around 64 seconds. We also observe rare but rapid colocalization of zyxin puncta on F-actin bundles that last at most 2 seconds (Movie S1, red box).

After the F-actin network formed, we flowed in a contraction mix containing 0.3 µM Alexa488-labeled G-actin, 0.65 µM PEG-LifeAct, 100 nM Halo-TMR-labeled zyxin, and 1 µM pre-assembled skeletal muscle myosin II filaments (Fig. 1B, right; t = 0 s). Consistent with previous studies, myosin II filaments decorate and contract the F-actin bundles, and some bundles break and collapse into asters (Fig. 1C–D, right; Movies S1-S2; Fig. S1A) (30). Within 400 s of adding myosin II filaments, zyxin puncta accumulate along actomyosin bundles (Fig. 1C–D, right). The zyxin intensity along actomyosin bundles shows multiple distinct maxima corresponding to individual puncta (Fig. 1E, right; t = 758 s). Zyxin and myosin intensities along the bundle are weakly correlated (Pearson correlation coefficient = 0.21), compared with a Pearson correlation coefficient of 0.04 for a spatially flipped control (Fig. S2). This is consistent with our previous work showing that LCR binding along bundles is largely independent of myosin localization (7). Kymographs show that bound zyxin puncta remain on actomyosin bundles for tens to hundreds of seconds and move together with the bundle as it is contracted by myosin II, appearing as diagonal traces that parallel those of the actin (Fig. 1F, right).

To test whether the increase in zyxin binding requires myosin II rather than flow itself, we flowed in a mix lacking myosin II filaments but otherwise identical in composition (Fig. S1B). Unlike the contraction mix flow experiments (Fig. 1C-1F, right), zyxin binding does not noticeably increase in this myosin-independent flow condition (Fig. S1B). This suggests that the increase in zyxin binding is a result of myosin-generated mechanical perturbations rather than flow.

Together, these data show that myosin II-mediated contraction increases the binding of zyxin puncta to F-actin bundles, and that bound puncta remain for tens of seconds or longer. Because PEG-LifeAct does not bind zyxin and 2 s imaging resolves individual binding events, this assay allows us to quantify important zyxin binding properties, including the number of molecules per punctum, how often these puncta bind, and how long they stay bound.

### Zyxin binds F-actin bundles as clusters of 2 to 3 molecules

To characterize the number of zyxin molecules in each punctum associated with bundles, we employed quantitative microscopy approaches. We estimated zyxin puncta sizes as the full width at half maximum (FWHM) of Gaussian fits to zyxin intensity peaks in linescans along F-actin and actomyosin bundles (Fig. 2A), measured at five frames across multiple timelapses to build the FWHM distribution (Fig. 2B). We also account for the lengths of the bundles and divided the number of puncta by the bundle lengths to obtain the density of zyxin puncta along the bundles. The FWHM of zyxin puncta varies from 0.28 to 1.0 µm across our measurements on F-actin and actomyosin bundles (Fig. 2B). The lower limit approaches the theoretical limit of 230 nm for our imaging conditions. The median FWHM for F-actin and actomyosin bundles are 0.50 µm and 0.46 µm, respectively (Fig. 2B). Thus, the puncta are near diffraction-limited with intensities that are independent of myosin. The histograms in Fig. 2B also show an increased binding frequency of similarly sized zyxin puncta on actomyosin bundles.

**Figure 2.**
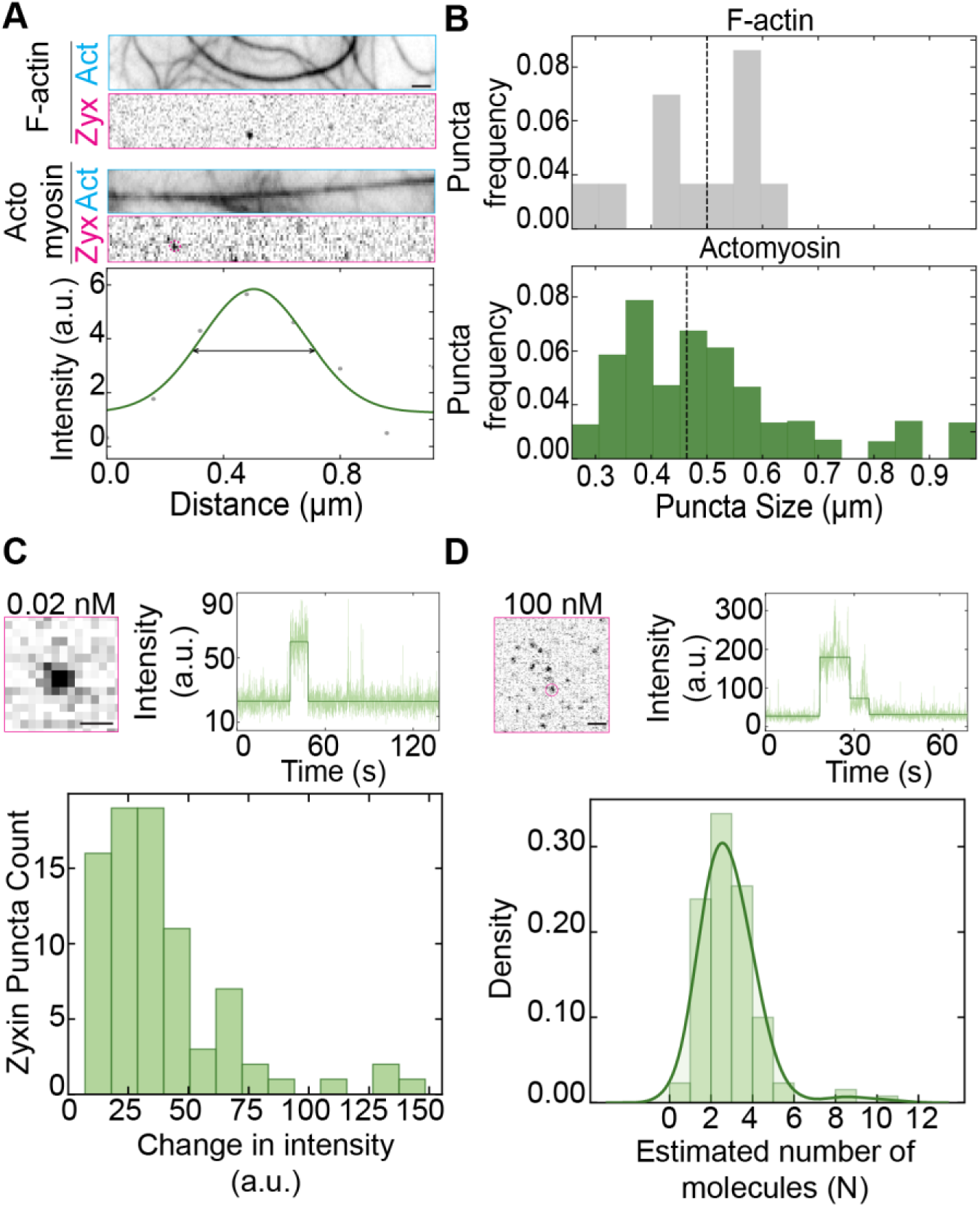
Full length zyxin puncta are near diffraction-limited and contain around 3 molecules. (A) (Top) Representative fluorescent images of the actin (Act) and corresponding zyxin (Zyx) channels showing an F-actin and an actomyosin bundle. Scale bar, 2 µm. (Bottom) Plot of the fluorescent intensity of zyxin from a linescan across the punctum encircled in the actomyosin zyxin channel above. The grey dots represent the raw intensity data and the green curve represents a Gaussian fitting of the data. The full width half max (FWHM) of the punctum is extracted from the plot as indicated by the arrows. (B) Puncta frequency distributions of size (FWHM) for zyxin puncta on F-actin bundles (top, grey) and actomyosin bundles (bottom, green). n = 5 measurements (1 bundle), N = 2 replicates for each condition. (C) (Top, left) Representative fluorescent image of a zyxin punctum in the landing assay at 0.02 nM. Scale bar, 1 µm. (Top, right) Plot of the mean fluorescence intensity across the zyxin punctum over time. (Bottom) Distribution of the change in intensity (maximum - minimum) in the single step fluorescence traces of zyxin single molecules (n = 82). (D) (Top, left) Representative fluorescent image of the zyxin field of view in the landing assay at 100 nM. Scale bar, 2 µm. (Top, right) Plot of the mean fluorescence intensity across the encircled zyxin punctum over time. (Bottom) Distribution of the estimated number of molecules in zyxin puncta at 100 nM (n = 130).

To estimate the number of molecules making up an individual zyxin punctum, we performed landing assays using zyxin with a high percentage of Halo-TMR labeling (85%) in the absence of F-actin. Fast imaging (33 frames/s) of previously photobleached coverslips enabled direct observation of labeled zyxin puncta as they landed. This landing assay requires working at a low zyxin concentration (20 pM), at which most zyxin puncta have single fluorescence photobleaching steps with a similar mean intensity (Fig. 2C, bottom). The single-step bleaching reflects that of a single fluorophore, or zyxin molecule (Fig. 2C, top). Employing the same imaging conditions, the landing assay was also done with 100 nM zyxin, the concentration at which most experiments in this study were performed. At this higher concentration, zyxin puncta of more variable brightness crowd the coverslip and photobleach in multiple steps (Fig. 2D, top). We compared the distribution of zyxin puncta intensities at 100 nM to the single molecule intensities to get an estimate of the number of zyxin molecules within each punctum. Under our experimental conditions, most puncta at 100 nM zyxin consist of clusters made up of 2 to 3 zyxin molecules (Fig. 2D, bottom). Therefore, zyxin accumulates on actomyosin bundles as near diffraction-limited puncta predominantly comprised of 2 to 3 zyxin molecules.

### Zyxin binding to actomyosin bundles is long-lived and independent of bundle size

To quantify zyxin binding across experiments, we analyzed zyxin kymographs along F-actin and actomyosin bundles (Fig. 3A). We considered any dynamic zyxin trace lasting at least 6 s (3 frames) as a binding event (Fig. 3A, magenta traces). Binding events fall into three types: puncta already bound at the start of the movie, puncta that bind and unbind during the movie, and puncta that remain bound at the end of the movie. If a trace was interrupted by a gap longer than 6 s, we counted it as two separate events. To exclude zyxin puncta stuck to the coverslip, we did not count traces that remained stationary (vertical in the kymograph; Fig. 3A, yellow traces).

**Figure 3.**
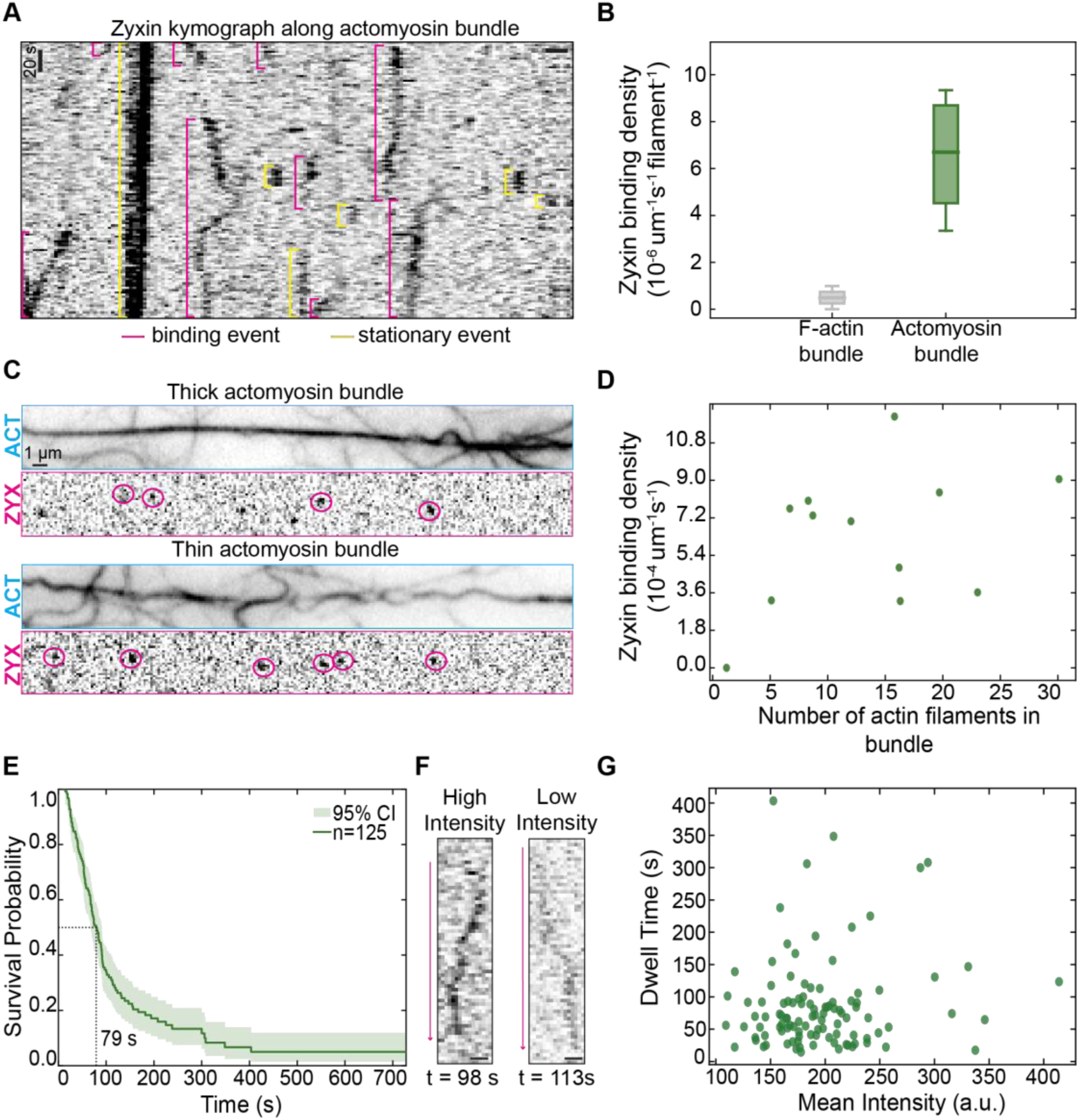
Zyxin puncta have increased binding and long residence times on actomyosin bundles. (A) Kymograph of the zyxin fluorescence over time along an actomyosin bundle. The magenta lines indicate zyxin binding events and the yellow lines show stationary zyxin points not considered. Vertical scale bar, 20 s. Horizontal scale bar, 1 µm. (B) Mean zyxin binding densities on actomyosin bundles before (grey) and after (green) flow. Zyxin binding densities represent zyxin events counts from kymographs normalized by the length of the bundle, the time of the timelapse and the estimated number of filaments within a bundle (before: n = 2 bundles, after: n = 4 bundles, N = 2 biological replicates). (C) Representative fluorescent images showing the actin (Act) and corresponding zyxin (Zyx) channels for a thick (top) and thin (bottom) actomyosin bundle. Scale bar, 1 µm. (D) Scatterplot of the zyxin binding events on actomyosin bundles against the estimated number of filaments within the bundle. (E) Kaplan-Meier analysis of zyxin binding events on actomyosin bundles. Dashed line indicates the median survival time of the zyxin puncta on actomyosin bundles. The shaded regions indicate the 95% confidence intervals. (n = 125) (F) Kymograph traces of zyxin puncta on actomyosin bundles of similar durations with higher (left) and lower (right) average intensities. Scale bar, 1 µm. (G) Scatterplot of the dwell times of uncensored zyxin binding events against their fluorescence intensities.

The number of actin filaments within a bundle varies significantly across bundles in a single field of view. We sought to take this variation into account by normalizing the actin fluorescence intensity of the bundle by that of a single filament. We estimated the number of filaments in F-actin and actomyosin bundles by normalizing the actin fluorescence intensity to that of a single filament. From this measurement, we estimate the number of actin filaments in bundles varies ∼15-fold, from 2 to over 30, reflecting a significant variation in the number of putative binding interactions across experiments. Therefore, to compare across different experiments, the zyxin binding density is reported as the number of zyxin binding events normalized by the number of actin filaments and bundle length over time. Employing this approach, we find that the zyxin binding density along F-actin bundles in the absence of myosin has a median of 0.5 x 10^−6^ µm^−1^ s^−1^ filament^−1^ (Fig. 3B, ‘F-actin bundle’). In contrast, the zyxin binding density increases ∼14-fold to around 6.7 x 10^−6^ µm^−1^ s^−1^ filament^−1^ along actomyosin bundles (Fig. 3B, ‘actomyosin bundle’).

To probe whether zyxin binding density depends on the number of actin filaments within a bundle, we investigated the relationship between actomyosin bundle size and zyxin binding density (Fig. 3C, Fig. 3D). Measuring the zyxin binding density on actomyosin bundles of varying thickness revealed that there is no correlation between the zyxin binding density and the number of filaments within an actomyosin bundle (Fig. 3C, Fig. 3D). This suggests that the number of active zyxin binding sites does not scale with the number of actin filaments, possibly because geometric constraints could prevent zyxin binding to the interior of the thicker bundles. An alternative hypothesis is that only a small subset of filament conformations is permissive to binding, as might arise on actomyosin bundles where tension is born only by a subset of filament sections and changes dynamically over time.

Since the zyxin kymographs along actomyosin bundles revealed binding events of variable duration, we sought to determine the binding lifetime of zyxin puncta (Fig. 3A, 3E). We extracted the duration of zyxin events where either zyxin associated and dissociated during the timelapse (uncensored) or zyxin remained bound (censored) throughout. Using a Kaplan-Meier estimator to account for censored and uncensored events, we constructed a survival curve for zyxin binding lifetimes (Fig. 3E). We found that the zyxin binding event lifetimes range between 6 s and 700 s, and that the median lifetime of zyxin puncta on actomyosin bundles is 79 s (Fig. 3E). These data are consistent with previous zyxin dwell time measurements on strained F-actin (23, 24).

To test whether binding lifetime depends on the number of zyxin molecules in a punctum, we measured the dwell times for puncta of varying intensities (Fig. 3F, 3G). Using uncensored events, we plotted the dependence of dwell times on the mean fluorescence intensities of the zyxin traces (Fig. 3G). Though the median bound zyxin lifetime is around 79 seconds, several zyxin puncta associated and dissociated on shorter timescales of tens of seconds. We found that the dwell times of zyxin puncta on actomyosin bundles are independent of the puncta intensities (Fig. 3F, 3G).

Together, these data and analyses reveal that myosin II increases zyxin binding to F-actin bundles ∼14-fold, and that bound zyxin puncta have a median lifetime of ∼80 s that does not depend on the intensity of the punctum. We also find that the zyxin binding density is independent of the actomyosin thickness. This suggests that the lifetime we measure is representative of rare strain-selective binding sites for a small number of zyxin molecules to F-actin, rather than reflecting a collective property of zyxin macromolecules.

### Each zyxin LIM domain is sufficient for strain-selective binding to actomyosin bundles

To further elucidate the mechanism of zyxin binding to actomyosin bundles, we examined the binding of zyxin LCR truncations to F-actin and actomyosin bundles. Previous cell and in vitro reconstitution studies have shown that zyxin LCR (residues 384–570; Fig. 4A, i) is necessary and sufficient for zyxin localization to SFSSs (7, 8, 23, 24, 31, 32). Consistent with this, zyxin LCR puncta bind actomyosin bundles and, like full-length zyxin, are dynamic along the bundle (Fig. 4A, i ; Movie S3). Zyxin LCR binding density increases ∼13-fold, from 0.4 × 10^−6^ µm^−1^ s^−1^ filament^−1^ on F-actin bundles to 5.0 × 10^−6^ µm^−1^ s^−1^ filament^−1^ on actomyosin bundles (Fig. 4B). Like full-length zyxin, LCR binding density does not depend on the number of filaments in the bundle (Fig. S3A). The median binding lifetime of the zyxin LCR on actomyosin bundles is 46 s, compared with 79 s for full-length zyxin (Fig. 4C). Thus, zyxin LCR binds actomyosin bundles with characteristics similar to those of full-length zyxin.

**Figure 4.**
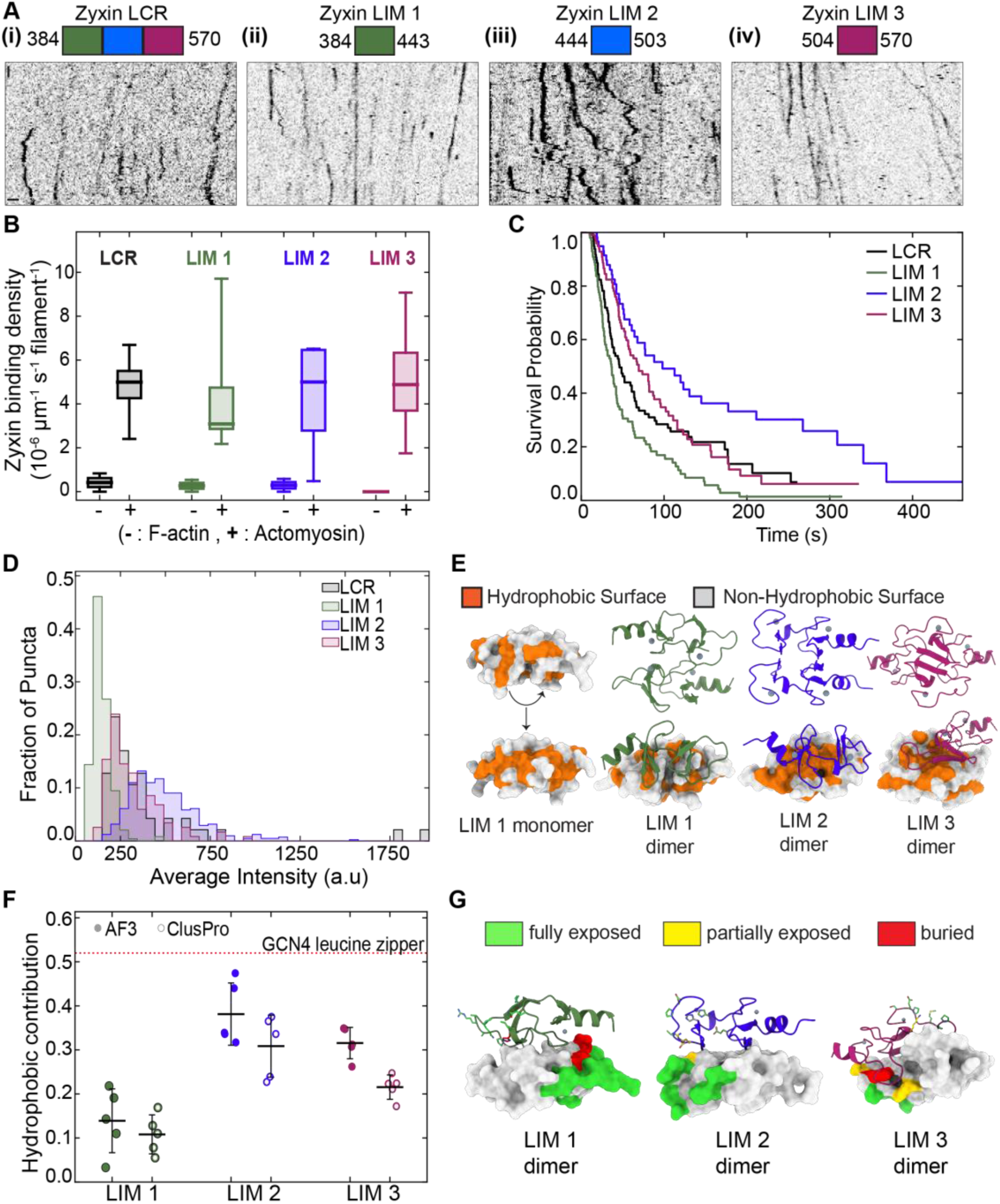
Single zyxin LIM domains are sufficient for strain-selective binding to actomyosin bundles. (A) (top) Domain organization of (i) zyxin LCR, (ii) zyxin LIM 1, (iii) zyxin LIM 2 and (iv) zxyin LIM 3. (bottom) Kymographs of the (i) zyxin LCR, (ii) zyxin LIM 1, (iii) zyxin LIM 2 and (iv) zyxin LIM 3 fluorescence along actomyosin bundles. Vertical scale bar, 20 s. Horizontal scale bar, 2 µm. (B) Box-and-whisker plots showing the binding densities of zyxin LCR, LIM 1, LIM 2 and LIM 3 constructs on F-actin and actomyosin bundles (before: n = 2 bundles, after: n= 4 bundles, N=2 biological replicates). The error bars represent the SEM in the measurements. (C) Kaplan-Meier analysis of zyxin LCR, LIM 1, LIM 2 and LIM 3 binding events on actomyosin bundles (n ≥ 57 events). (D) Histograms showing the distributions of the average intensities of zyxin LCR, zyxin LIM 1, zyxin LIM 2 and zyxin LIM 3 puncta (n = 2 fields of view, N = 2 biological replicates for each construct). (E) (left) Surface representation of a predicted zyxin LIM 1 monomer showing hydrophobic residues (orange) and non-hydrophobic residues (grey) at two different orientations (top, bottom). (top, right) Ribbon representations of AlphaFold3 predictions of zyxin LIM 1 (green), zyxin LIM 2 (indigo), zyxin LIM 3 dimers (plum). (bottom, left) AlphaFold3 dimer predictions with a surface representation of one LIM monomer and a ribbon representation of the other monomer. (F) Superplots showing the hydrophobic contribution factor of each LIM domain at the homodimer interface for AlphaFold3 (AF3, filled circles) and ClusPro (hollow circles) predictions. (n = 5 poses). The red dotted line represents the mean hydrophobic contribution factor of predicted GCN4 leucine zipper dimers from AlphaFold3 predictions. (G) AlphaFold zyxin LIM dimer predictions with a ribbon representation of one monomer (top) and surface representation (bottom) of the other monomer. Putative actin-interacting residues on the LIM dimers are shown as sticks (ribbon view) and colored residues (surface view). The residue colors correspond to amino acids that are fully exposed (green), partly exposed (yellow) and buried (red).

To determine whether a single LIM domain is sufficient for binding, we truncated the zyxin LCR into its individual LIM domains: LIM 1 (residues 384–443), LIM 2 (444–503), and LIM 3 (504–570) (Fig. 4A, ii–iv). In cells, individual zyxin LIM domains do not localize to SFSSs, two tandem LIM domains localize weakly, and three tandem LIM 1 or LIM 3 domains localize as well as the full LCR (7). In contrast, we find that each individual LIM domain binds actomyosin bundles (Fig. 4A, ii-iv; Movies S4–S6). Binding of LIM 1, LIM 2, and LIM 3 is near background on F-actin bundles and increases at least 11-fold on actomyosin bundles (Fig. 4B). Like full-length zyxin and the LCR, single LIM domain binding density does not depend on the number of filaments in the bundle (Fig. S3B-D). The median binding lifetimes of LIM 1 (36 s), LIM 2 (98 s), and LIM 3 (69 s) are in the same range as full-length zyxin (79 s) and the LCR (46 s) (Fig. 4C).

Although the single LIM domains bind actomyosin bundles similarly, their puncta differ in brightness. To quantify this, we measured the integrated fluorescent intensity of each punctum on actomyosin bundles (Fig. 4D; *n* ≥ 47 puncta per construct). The LIM 2 puncta have the highest mean intensity (492 a.u.) followed by the LCR puncta (397 a.u.), the LIM 3 puncta (313 a.u.), and the LIM 1 puncta (145 a.u., Fig. 4D). Full length zyxin puncta have a mean intensity of 239 a.u. (Fig. S4A) that falls between that of LIM 1 and LIM 3 puncta. Because full-length zyxin puncta contain 2 to 3 molecules (Fig. 2), these data suggest that LIM 2 forms larger clusters than full-length zyxin, and that LIM 2 has a greater tendency to cluster than LIM 1 or LIM 3.

To address whether LIM–LIM interactions might explain differences in cluster size, we predicted homodimer structures of each LIM domain using two independent approaches, AlphaFold 3 (33) and ClusPro docking (34–39), and mapped the hydrophobic residues at each predicted dimer interface (Fig. 4E, Fig. S4B). Since hydrophobic interactions often contribute to protein self-association (40), we quantified the hydrophobic contribution at each predicted interface, defined as the fraction of hydrophobic residues at the dimer surface of one monomer interacting with hydrophobic residues on the other monomer (Fig. 4F). With both approaches and consistent with slight differences in their propensities to cluster, the hydrophobic contribution is highest for LIM 2 (AlphaFold 3: 0.38; ClusPro: 0.31), intermediate for LIM 3 (0.32; 0.22), and lowest for LIM 1 (0.14; 0.11) (n = 5 models per domain; Fig. 4F). For comparison, the hydrophobic contribution at the dimer interface of the GCN4 leucine zipper, a well-characterized hydrophobic dimer, is 0.52 (Fig. 4F) (41). Hydrophobic contributions trend positively with LIM domain puncta sizes (Fig. 4D, Fig. 4F, Fig. S7A), suggesting that hydrophobic interactions may promote LIM self-association into dimers or smaller oligomers.

We next examined whether LIM self-association through hydrophobic interactions is compatible with F-actin binding. Previous all-atom molecular dynamics simulation of an actin filament subjected to 500 pN of pulling forces revealed a metastable crack site along the actin protofilament to which LIM domains preferentially dock (17). Using the ClusPro docking software, we used this mechanically strained F-actin 13-mer with the crack site as the receptor and the LIM 1, LIM 2 and LIM 3 monomers as ligands to identify potential LIM binding sites on the F-actin 13-mer (Fig. S6A, S6B). As previously shown, most of the predicted poses involve the LIM monomers binding the F-actin 13-mer at the metastable crack site (Fig. S6C) (17). To identify potential LIM-actin interacting residues, we used the top 6 predicted poses for each LIM monomer docked to F-actin and quantified the frequency of interactions of each amino acid on a LIM monomer to the three neighboring actin subunits at the crack site. The LIM-actin interactions were classified as electrostatic, hydrogen bonding, hydrophobic or van der Waals, and we considered the amino acids on the LIM monomers that interact with actin subunits at the crack site in at least 5 of the top 6 poses (Fig. S7B-D). Interestingly, as previously pointed out (17, 31), several arginine residues on the different LIM domains were identified as putative actin-interacting residues (Fig. S7B-D). To identify whether the predicted actin-interacting residues on the LIM monomers are still available for actin binding in the LIM homodimers, we quantified the solvent accessible surface areas of these residues on the LIM monomers and LIM homodimers. We categorized each LIM amino acid as fully exposed (> 90%, green), partially exposed (10-50%, yellow) and buried (<10%, red) (Fig. S7B-D). For each LIM homodimer prediction from AlphaFold 3, different amino acids were either fully exposed, partially buried or fully buried (Fig. 4G, Fig. S7B-D). Since most of the actin-interacting amino acids are solvent-exposed across the different predicted models for each LIM domain, this suggests that the predicted LIM dimers could still bind strained F-actin.

Together, these data show that each zyxin LIM domain is sufficient for strain-selective binding to actomyosin bundles on its own, with binding densities and lifetimes similar to those of full-length zyxin and the zyxin LCR. The single LIM domains differ in cluster size, which we hypothesize arises from hydrophobic interactions between LIM domains that leave a cluster surface available for F-actin binding.

## DISCUSSION

Here we show that zyxin binds actomyosin bundles as clusters of 2–3 molecules at rare, myosin-generated sites, and that a single LIM domain is sufficient for this binding (Fig. 1, 2). Myosin II, via mechanical perturbations, increases zyxin binding to F-actin bundles ∼14-fold (Figs. 1, 3). Bound zyxin puncta have a median lifetime of ∼80 s that is independent of the number of zyxin molecules in the punctum (Fig. 3). Likewise, the binding density of the zyxin puncta is independent of the thickness of the actomyosin bundle (Fig. 3). Each of zyxin’s three LIM domains alone binds actomyosin bundles with binding density and lifetime similar to those of the full-length protein (Fig. 4).

Zyxin puncta contain 2–3 molecules in solution, the same size as puncta that associate with actomyosin bundles (Fig. 2). Several observations suggest that this clustering is not required for strain-selective binding. Binding lifetime is independent of punctum intensity (Fig. 3G), purified LCRs are monomeric in solution (7), and LIM 1 binds actomyosin bundles with similar characteristics as zyxin despite forming the dimmest puncta (Fig. 4). Self-association is nonetheless a common feature of LIM proteins: cysteine-rich protein (CRP) family proteins self-associate through one LIM domain and bind F-actin through another, which allows them to bundle filaments (42–45). Our computational models suggest that hydrophobic interactions at the predicted LIM–LIM interfaces may drive the clustering of zyxin LIM domains (Fig. 5A), particularly LIM 2, while leaving a surface of the dimer available to bind F-actin (Fig. 4E–G). Because hydrophobic interactions have also been proposed to help mediate LIM domain binding to strained F-actin (23), it will be important to test whether the same surfaces facilitate self-association and F-actin binding, for example by mutating residues at the predicted interface. Interestingly, LIM 1 and LIM 3 are predicted to form antiparallel dimers while LIM2 uniquely forms a parallel dimer across all AlphaFold3 models. Previous studies have shown that dimer symmetry can dictate stability and function (46, 47), suggesting further investigation into the link between LIM dimer symmetry and self-clustering.

**Figure 5.**
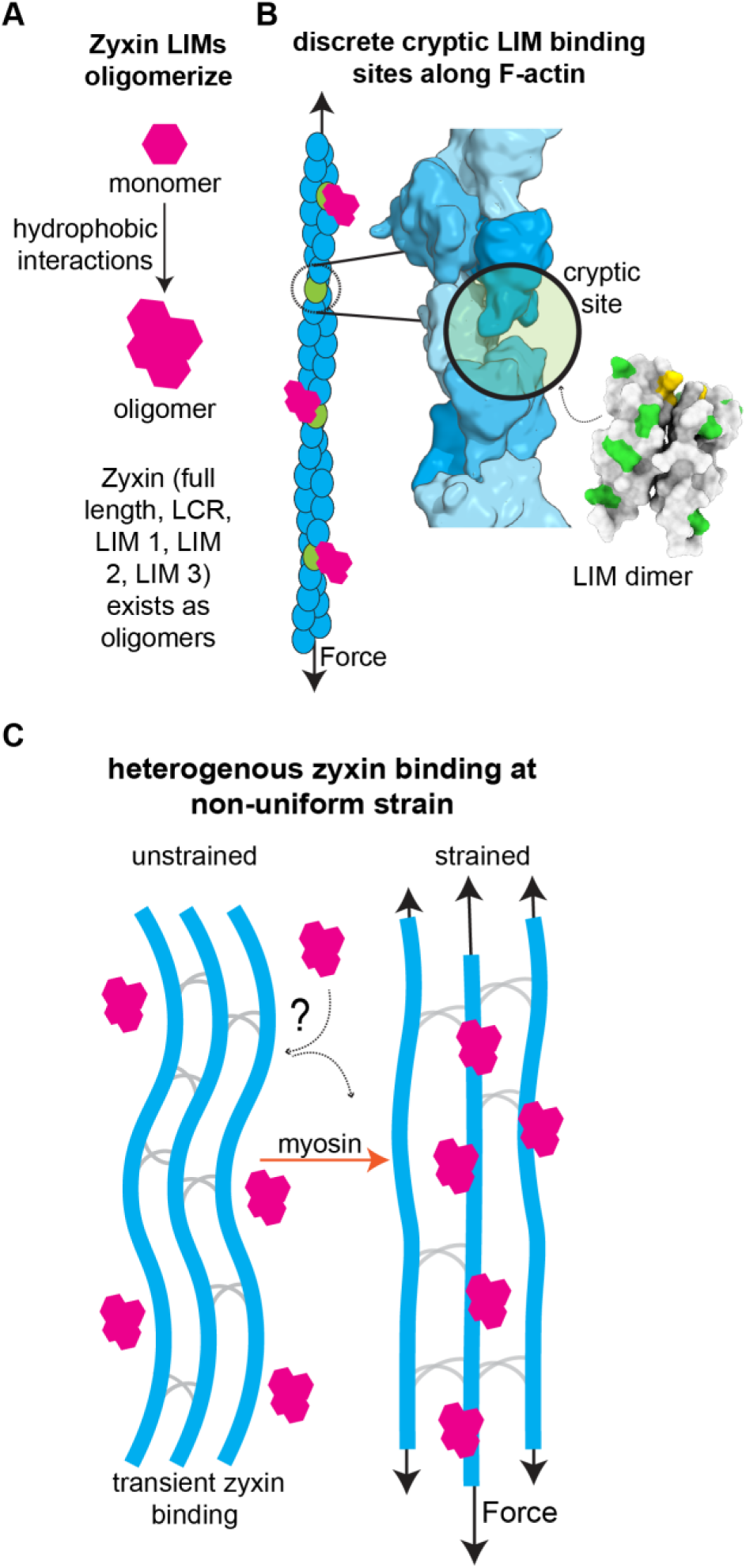
Molecular, filament and bundle models explaining strain-selective zyxin puncta binding. (A) Single zxyin LIM domains, zyxin LCR and full length zyxin can oligomerize via hydrophobic interactions to form multimers. (B) Force along an actin filament reveals cryptic binding sites that zyxin LIM oligomers recognize and bind. These LIM binding sites are discrete and rare occurrences along the actin filament. Actin-interacting amino acids (fully exposed – green, partially exposed – yellow) on LIM oligomers are still available to bind the F-actin cryptic site. (C) Actin filaments within actomyosin bundles experience non-uniform strain, resulting in the heterogeneous accumulation of zyxin on particular actin filaments along F-actin bundles.

Our data are consistent with LIM binding to discrete sites along actin filaments induced by myosin activity. All-atom molecular dynamics simulations previously showed that tension can induce local failure in D-loop binding to cause metastable crack sites along the actin filament (Fig. 5B) (17). Further, these simulations suggested preferential binding of LIM domains to these crack sites through salt bridge and hydrophobic interactions. The sizes and distribution of LIM puncta we observe is consistent with rare and localized binding interfaces to actin filaments. Our observation of discrete binding sites differs from a recent study in which zyxin formed elongated patches, averaging 1.8 µm in length, and built bridges between discrete broken actin filaments (23, 24). This difference could arise from subtle experimental differences, which could result in changes in purified zyxin oligomerization or the local environment of the actin filament. Binding partners that recognize lattice defects to repair biopolymers has been appreciated as an error correction mechanism in DNA (48) and microtubules (19). Our work expands the understanding of how LIM proteins serve as a similar mechanism for actin filaments, as a mechanism of force sensing along actin filaments.

At the scale of actomyosin bundles, our data are consistent with a heterogeneous distribution of tension along actin filaments (Fig. 5C). We considered three scenarios: (i) If every filament carried binding sites, binding would scale with the number of filaments, (ii) if myosin-generated load were shared equally among filaments, strain per filament, and therefore binding density, would decrease as bundles thicken, and (iii) if strain were distributed non-uniformly, with only a subset of filaments or filament segments highly strained at any time, binding density would be independent of bundle thickness. Our data are most consistent with scenario (iii). Because we cannot measure strain directly, this conclusion is inferred from the dependence of binding on myosin. An alternative hypothesis is that zyxin may be unable to reach filaments in the interior of thicker bundles, which would also make binding independent of bundle thickness. Single-filament force spectroscopy is needed to fully understand the density of LIM binding sites along the actin filament at different levels of tension.

Our data show that a single zyxin LIM domain is sufficient for strain-selective binding in vitro. Conversely, in cells single zyxin LIM domains do not localize to stress fiber strain sites, and three tandem LIM 1 or LIM 3 domains are needed to match localization of the full LCR (7). These cell data led us to propose that each LIM domain binds strained F-actin weakly, and that tandem domains spaced by short linkers add avidity (7, 21). Our finding that single LIM domains have lifetimes (36–98 s) similar to the LCR (46 s) and full-length zyxin (82 s), suggest that avidity is not required for binding in vitro (Fig. 4C). Our in vitro reconstitution lacks the many actin-binding proteins present in cells, which likely contributes to the difference in cells. In cells, tandem LIM domains may be required for zyxin to compete with abundant actin-binding proteins for a limited number of strain-induced sites. Alternatively, multiple LIM domains may allow strain-selective binding to be regulated by other binding partners. Individual zyxin LIM domains bind distinct partners, including CRP1 (LIM 1) (49), the transcriptional repressor HESX1 (LIM 2) (50), and SIRT1 (LIM 3) (51). If each LIM domain recognizes the same strain-induced site, competition between F-actin and these partners could regulate where zyxin binds. Consistent with this idea, individual LIM domains of the zyxin family member LPP are each weakly targeted to focal adhesions (52).

Overall, our work identifies a single LIM domain as the minimal unit of strain-selective binding of zyxin to F-actin, and shows that zyxin recognizes rare, myosin-generated sites on actin filaments as small clusters of 2–3 molecules. These findings provide a framework for understanding how LIM proteins with diverse domain organizations read the mechanical state of the actin cytoskeleton.

## Acknowledgements

K.D.B was supported by the NIH/NIBIB training grant T32EB009412 (Graduate Program in Biophysical Sciences, University of Chicago). M.L.G. acknowledges support from NIH R35GM156484 and is a Biohub Investigator. D.R.K. acknowledges support from NIH R35 GM153234. A.R.D. acknowledges support from NIH R35GM136381. This work benefitted from the Physics Frontier Center for Living Systems funded by the National Sciences Foundation (NSF PHY-2317138).

## Author Contributions

Conceptualization, K.D.B., M.L.G., D.R.K. ;

Methodology, K.D.B., M.L.G., D.R.K., C.S., D.L. ;

Formal Analysis, K.D.B.;

Investigation, K.D.B. ;

Writing – review and editing, K.D.B., M.L.G., D.R.K., A.R.D., C.S., D.L. ;

Visualization, K.D.B.;

Supervision, M.L.G., D.R.K., A.R.D., C.S., D.L.;

Funding acquisition, M.L.G., D.R.K, A.R.D.

## Declaration of AI usage

During the preparation of this work, the authors used Claude (Anthropic) to (i) draft and debug code to analyze and plot the quantified data and (ii) improve the language and readability of author written text. The authors reviewed and edited all output and take full responsibility for the content of the publication.

## MATERIALS & METHODS

### Plasmid construction for protein expression

A CMV-promoter plasmid containing Homo sapiens zyxin with a monomeric GFP was acquired from GeneCopoeia (EX-M0938-M98-B) and was linearized with the restriction enzymes XhoI and NotI. Gibson assembly of the linearized vector with a gene fragment (Twist Bioscience) containing a TEV-3C-HaloTag moiety was performed to obtain the final full length zyxin vector, Zyxin-TEV-3C-HaloTag-GFP used for protein expression in mammalian culture.

The bacterial expression constructs for the individual zyxin LIM domains (LIM 1-Halo-6XHis, LIM 2-Halo-6XHis, LIM 3-Halo-6XHis) were designed and constructed in a similar manner. The amino acid sequences for LIM 1, LIM 2 and LIM 3 were matched to the UNIPROT Q15942 entry for human zyxin. The KV1092 plasmid from the Kovar lab was linearized with restriction enzymes XhoI and NdeI. Gene fragments (Twist Bioscience) containing the protein moiety of interest were inserted in the linearized KV1092 vector using Gibson assembly to obtain the bacterial expression plasmids. Zyxin LCR Halo was a gift from the Alushin Lab. Each construct comprised residues 384-443 for LIM 1, 444-503 for LIM 2 and 504-570 for LIM 3.

### Protein expression

#### Mammalian expression of full length zyxin and zyxin LCR

Mammalian expression plasmids encoding full length zyxin and zyxin LCR were transformed into NEB 5-alpha competent E.coli, High Efficiency cells (New England Biolabs). 200 mL of NEB 5-alpha cells were cultured overnight in LB at 37 °C. The NEB 5-alpha were then harvested to extract the expression plasmids using the PureLink™ HiPure Plasmid Maxiprep Kit (Invitrogen, K210007). HEK 293-F cells were passaged and grown in FreeStyle™ 293 Expression Medium (Gibco, 12338018) to a density of 1 million cells/mL. The expression plasmids were mixed and incubated with PEI and OptiPro medium (Gibcon, 12309050). The cells were then transfected by mixing the plasmid mixture with the cells at a concentration of 1 µg plasmid/mL of cells. The transfected cells were shaken at 37 °C and harvested after 72 h. The transfected cells were spun and any cell pellet was washed and stored in a -80 °C freezer.

#### Bacterial expression of individual zyxin LIM constructs

Individual zyxin LIM domains (zyxin LIM 1, zyxin LIM 2, zyxin LIM 3) were transformed in BL21-CodonPlus (DE3)-RIPL (Agilent, 230280) competent cells. 5 mL TB media were inoculated overnight at 37 °C with the single bacterial colonies. The 5 mL TB cultures were transferred to 50 mL medium TB cultures which were grown at 37 °C for 3 h. 10 mL of the inoculated medium TB culture was then transferred to 500 mL of fresh TB medium. The optical density (OD600) of the TB medium was monitored and expression was induced at an OD600 of 0.6 by adding 0.5 mM IPTG. The cells were grown at 16 °C for 16 h. The cells were harvested, spun and the cell pellet was stored in a -80 °C freezer.

### Protein Purification and labeling

#### Full length zyxin and zyxin LCR purification

Cells were lysed using a sonicator in lysis buffer (25 mM Tris-HCl pH 8, 150 mM NaCl, 5 mM BME, 2 mM ATP, 0.2% NP40, 2 mM MgCl2) with a tablet of cOmplete™, EDTA-free Protease Inhibitor Cocktail (Roche, 11873580001). The cell lysate was clarified by centrifuging at 20000 × g and 4 °C for 30 min. The supernatant was incubated with ChromoTek GFP-Trap® Agarose (Proteintech) bead slurry for 1.5 h at 4 °C. The beads were spun, washed and incubated with HRV-3C protease (GenScript, Z03092-100) overnight at 4 °C. The beads slurry was spun and the supernatant containing the construct of interest was harvested. The protein was further clarified through anion exchange and was stored in 50 mM Tris-HCl pH 8, 50 mM NaCl, 1 mM DTT and flash frozen.

#### Single LIM domain purification

Cells were lysed using a sonicator in lysis buffer (10 mM HEPES, 0.02% NaN3, 50 µM ZnCl2, 150 mM NaCl, 10 mM BME) with a tablet of cOmplete™, EDTA-free Protease Inhibitor Cocktail (Roche, 11873580001). The cell lysate was clarified by centrifuging at 18000 × g and 4 °C for 45 min. The supernatant was incubated with Talon metal affinity resin (Takara Bio, 635501) for 1 hour at 4 °C. The beads were washed with wash buffer (10 mM HEPES, 0.02% NaN3, 50 µM ZnCl2, 150 mM NaCl, 10 mM BME) and the protein was eluted using an imidazole-containing elution buffer (10 mM HEPES, 0.02% NaN3, 50 µM ZnCl2, 500 mM Imidazole, 150 mM NaCl, 10 mM BME). The protein was further clarified through anion exchange and was stored in 50 mM Tris-HCl pH 8, 50 mM NaCl, 1 mM DTT and flash frozen.

#### Actin purification

Actin was purified from chicken skeletal muscle acetone powder by a cycle of polymerization and depolymerization and gel filtration as described in (53).

#### Myosin purification

Skeletal muscle myosin was purified from fresh chicken breast muscle. Briefly, ground muscle was extracted in high-salt phosphate buffer (0.3 M KCl, 150 mM potassium phosphate, pH 6.6, 20 mM EDTA, 5 mM MgCl_2_, 1 mM ATP). Myosin was purified by repeated precipitation at low ionic strength, and actomyosin was removed by centrifugation at 0.28 M and 0.25 M KCl. Purified myosin was dialyzed into 0.6 M KCl, 25 mM potassium phosphate, pH 6.6, 10 mM EDTA, 1 mM DTT.

#### Protein Labeling

TMR-Halo ligand (Promega) was added to different zyxin constructs in a 2:1 molar ratio and the mixture was rocked for 2 h at 4 ℃. The protein-dye mix was then dialyzed overnight before flash freezing the labeled protein. Gel-filtered actin was labeled with Alexa 488 NHS ester on exposed lysine residues.

### LifeAct-PEG crosslinker synthesis

Azide-functionalized LifeAct peptides were synthesized using solid phase synthesis and validated using LC-MS. The LifeAct peptides were crosslinked to a 7.1 kDa PEG polymer (Creative Polymer) via copper-catalyzed azide–alkyne cycloaddition as described in (28). The product purity was validated using NMR.

### Contractile network assay and TIRF imaging

#### TIRF chamber preparation

24 × 40 mm glass coverslips and 25 × 75 mm glass slides (FisherFinest) were cleaned by sonication in a bath of 2% Hellmanex III cleaning solution (Hellma) at 60 ℃ for 30 min. The coverslips and glass slides were then air dried. The glass coverslips and glass slides were stuck perpendicularly to each other using the Nitto 5015ELE double-coated adhesive tape (0.160 mm) to make TIRF chambers.

#### Contractile network assay

A mixture of small unilamellar vesicles (SUV) made from egg phosphatidylcholine (Avanti) was incubated in a TIRF chamber to passivate the coverslip. The SUV mixture was washed by flowing an SUV buffer (10 mM Tris pH 7.4, 150 mM NaCl, 2 mM CaCl2) to remove any non-adherent SUV from the TIRF chamber. 3 µM G-actin (10% Alexa Fluor 488-labeled), 1.3 µM 7 kDa PEG-LifeAct crosslinker and 100 nM labeled zyxin construct were mixed with polymerization TIRF buffer [10 mM imidazole (pH 7.0), 50 mM KCl, 1 mM MgCl_2_, 1 mM ethylene glycol tetraacetic acid (EGTA), 50 mM dithiothreitol (DTT), 0.2 mM ATP, 50 µM CaCl2, 15 mM glucose, 20 µg/mL catalase, 100 µg/mL glucose oxidase, and 0.5% (400 cP) methylcellulose] and flowed in the TIRF chamber. A timelapse TIRFM movie was started once the bundled actin filaments formed a crosslinked network. The timelapse TIRFM movies were taken using a cellTIRF 4Line system fitted to an Olympus IX71 microscope (100× TIRF oil objective, N.A. = 1.49) and an iXon EMCCD camera. The microscope and camera interfaces were controlled using the CellSens software. After 5-10 min of imaging, a contraction mix consisting of 1 µM pre-assembled myosin II filaments along with the same components of the initial TIRF reaction was flowed while simultaneously imaging. The myosin II filaments were pre-polymerized by mixing a myosin II stock solution in low salt conditions and incubating over ice for 1 hour. Images were acquired at one frame every 2 s with an exposure time of 50 ms and 20% laser power, for a total movie duration of 40 min.

### Image processing and data analysis

#### Zyxin binding event counts from kymographs

Corresponding timelapse movies for the actin and zyxin channels were first background subtracted using the rolling ball radius background subtraction on ImageJ (ball radius of 50 pixels for actin and 5 pixels for zyxin). For movies corresponding to pre and post flow conditions, thick F-actin bundles were identified. The segmented line tool (width = 5) was used to trace regions of interest along the F-actin bundle for at least 100 frames. The regions of interest were transferred to the zyxin channel and a custom-built FIJI script was used to generate a zyxin kymograph.

The following rules were followed to count zyxin binding events on the kymographs: (i) traces already present at the start of the kymograph were considered (ii) traces still present at the end of the kymograph were also considered (iii) traces that started and ended within the duration of the kymograph were considered (iv) traces lasting less than 6 s were ignored (v) any trace with a break of at least 6 s was split and counted as two separate binding events. (vi) Traces that remained stationary over the full kymograph were excluded as zyxin bound to the coverslip.

#### Actin Bundle Thickness

For each timelapse, 5 single actin filaments were identified and a mean intensity for a single filament was calculated. The intensities of 3 control single filaments were divided by the mean intensity calculated to ensure the calculated mean intensity returned a filament number between 0.5 to 1.5 for the control filaments. To measure the thickness of an F-actin bundle, the segmented line tool (width = 5) was used to trace along the length of the F-actin bundle for at least 100 frames. The mean bundle intensity for each frame was calculated and was divided by the calculated mean intensity for a single filament to get the mean number of filaments in the bundle at each frame. To find the F-actin bundle thickness, number of filaments in the bundle for each frame were averaged.

#### Zyxin binding density

For a certain bundle, the number of zyxin binding events from a kymograph were counted and divided by the length of the bundle and the duration of the kymograph considered. To normalize the zyxin binding density by the bundle thickness, the zyxin binding density was divided by the estimated number of filaments within the bundle.

#### Zyxin punctum width

F-actin and actomyosin bundles were selected at 5 different frames within a timelapse. For each frame along a bundle, a linescan was drawn across any zyxin punctum lying on the bundle and the intensity profile of the zyxin punctum was obtained. A gaussian function was fitted through the raw intensity values of the zyxin punctum and the full width at half-maximum of the gaussian function was calculated. The number of spots for each condition (pre and post myosin flow) was normalized by the lengths of the bundles considered.

#### Landing assay for zyxin molecule counting

20 pM of zyxin were flowed in an unpassivated TIRF chamber. The TIRF chamber coverslip was photobleached at 100% laser power using our cellTIRF 4Line system. TIRF timelapse movies of zyxin molecules landing on the photobleached coverslip were collected at one frame every 30 ms. Linescans were drawn across zyxin puncta that landed on the coverslip and the mean intensity profile of the zyxin puncta were obtained over the timelapse. Any puncta exhibiting single step photobleaching were saved and their mean intensities were calculated. The mean of these intensities defined the intensity of a single zyxin molecule.

The same experiment was repeated for 100 nM of zyxin. The mean intensities of landing puncta were calculated and divided by the mean intensities of single zyxin molecules to estimate the number of zyxin molecules within each punctum.

#### Lifetime measurements

Using the kymographs generated to count the zyxin binding events, the binding events were divided as uncensored events (bound and unbound during the timelapse) and censored events (bound and stayed bound at the end of the timelapse). The durations of each event were quantified using the kymograph and the survival function was estimated from the censored and uncensored event durations using the Kaplan–Meier method. The median of the plots provided us with an estimate of the zyxin lifetime on actomyosin bundles.

#### Zyxin punctum intensity

For each construct, regions of interest were drawn around zyxin puncta bound to actomyosin bundles and the mean intensity of each punctum was measured after background subtraction. Measurements were made at 2 frames per timelapse.

### Computational Methods

#### AlphaFold 3 and ClusPro predictions

AlphaFold 3 (33, https://alphafoldserver.com) was used to generate (i) predicted structures of individual zyxin LIM domains (two Zn2+ ions included) and (ii) predicted dimers of zyxin LIM domains (four Zn2+ ions included). Predicted structures of the zyxin LIM monomers were uploaded as ligand and receptors on the ClusPro webserver (35 – 39, https://cluspro.org) and the top 5 LIM homodimer models were considered. Similarly, all 5 predicted homodimer models from AlphaFold 3 were considered.

#### Hydrophobicity and LIM dimer interface

The LIM homodimer interfaces were analyzed using a custom Python script in ChimeraX (version 1.11.1). Briefly, the solvent accessible surface area (SASA) was calculated using a 1.4 radius Å probe and the ChimeraX default atomic radii. Following the MolPatch definition (54) , Ala, Cys, Phe, Ile, Leu, Met, Val, Trp and Tyr were classified as hydrophobic and all other residues were classified as non-hydrophobic.

For each monomer within the homodimer, the buried surface area (BSA) was calculated as the SASA in the isolated monomer minus the SASA of the monomer in the dimer. The hydrophobic buried surface area (hBSA) was calculated in the same way by only looking at the hydrophobic residues.

To calculate the hydrophobic contribution (Fig. 4F), we looked at the fraction of hydrophobic SASA of each monomer buried by hydrophobic residues of its corresponding partner monomer in a dimer, summed over both monomers and divided by the buried surface area of the dimer.

#### LIM-actin interactions

An actin 13-mer with a crack site (17) and monomeric zyxin LIM domains were uploaded as receptor and ligand to ClusPro. The resulting docked structures consisted of docked zyxin LIM domains at the crack site (CS) of the 13-mer, the end of the 13-mer and the side of the 13-mer. The top 6 docked poses of LIM-Actin at the CS were considered for each zyxin LIM domain. For each docked pose, any amino acid on the actin interface within 4 Å of the zyxin monomer was considered and its corresponding interaction to a zyxin amino acid was classified as (i) electrostatic/salt bridges, (ii) H-bonding, or (iii) van der Waals/hydrophobic. The frequency and nature of interaction of each zyxin amino acid residue across the top 6 docked poses was tabulated. Any actin-zyxin amino acid pair present in at least 5 out of the top 6 docked poses was considered a candidate actin-zyxin interaction.

#### Exposure analysis

To determine if a potential actin-interacting amino acid on zyxin is buried in the predicted homodimer structures, we calculated the per-residue SASA of a potential actin-interacting zyxin residue in an isolated zyxin monomer and in the predicted zyxin dimer. We then calculated the fraction of the amino acid residue buried by the dimerization and classified this fraction as follows: exposed (< 10% buried), partially buried (10–50% buried) and fully buried (>50% buried).

## ABBREVIATIONS

F-actin: (filamentous actin)
LIM: (LIN-11, Isl-1, and Mec-3)
LCR: (LIM containing region)
TIRF: (total internal reflection fluorescence)
SFSS: (stress fiber strain site)
FWHM: (full width at half maximum)

