## Supplemental Figures for "A single LIM domain is sufficient for strain-selective binding of zyxin to F-actin"

### SI Appendix

#### 1 Supplementary Figures

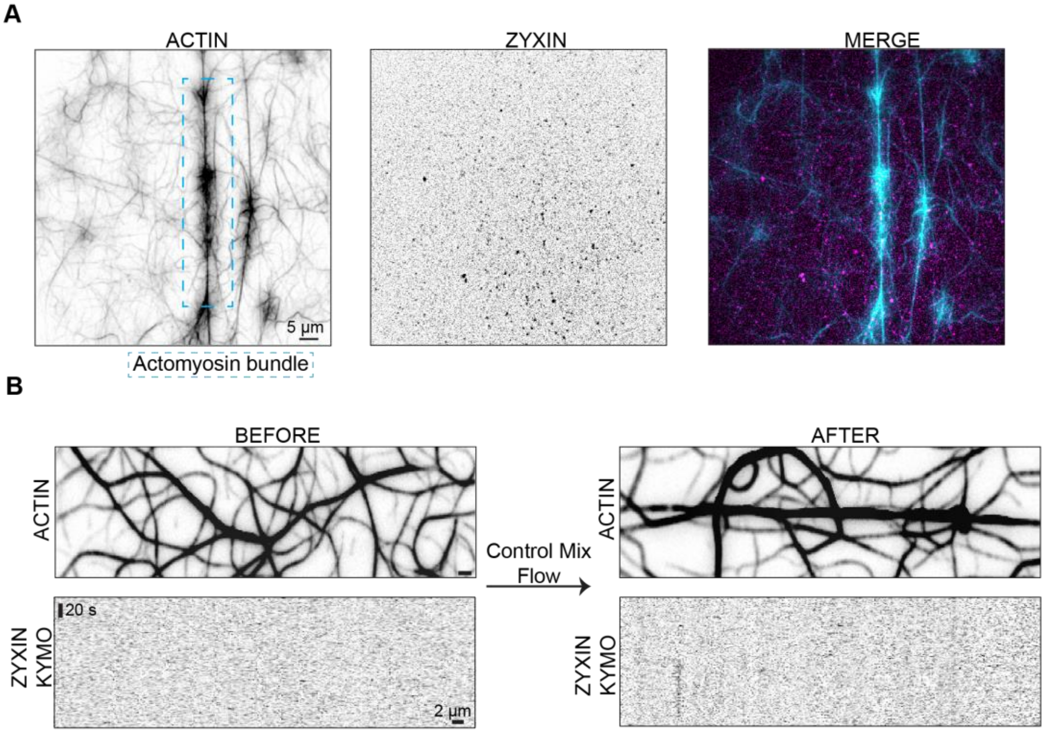

A
ACTIN
ZYXIN
MERGE
5 µm
Actomyosin bundle
B
BEFORE
AFTER
ACTIN
Control Mix Flow
ACTIN
ZYXIN KYMO
20 s
2 µm
ZYXIN KYMO


2

**Figure S1 (related to Figure 1)**

(A) Larger view of field after myosin flow showing actomyosin bundles of various thicknesses (Actin) and the corresponding zyxin and merged channels. Scale bar, 5 µm.

(B) Control flow experiments showing F-actin bundles before and after control flow mix (no myosin) along with corresponding zyxin kymographs along the F-actin bundles. Vertical scale bar, 20 s. Horizontal scale bar, 2 µm.

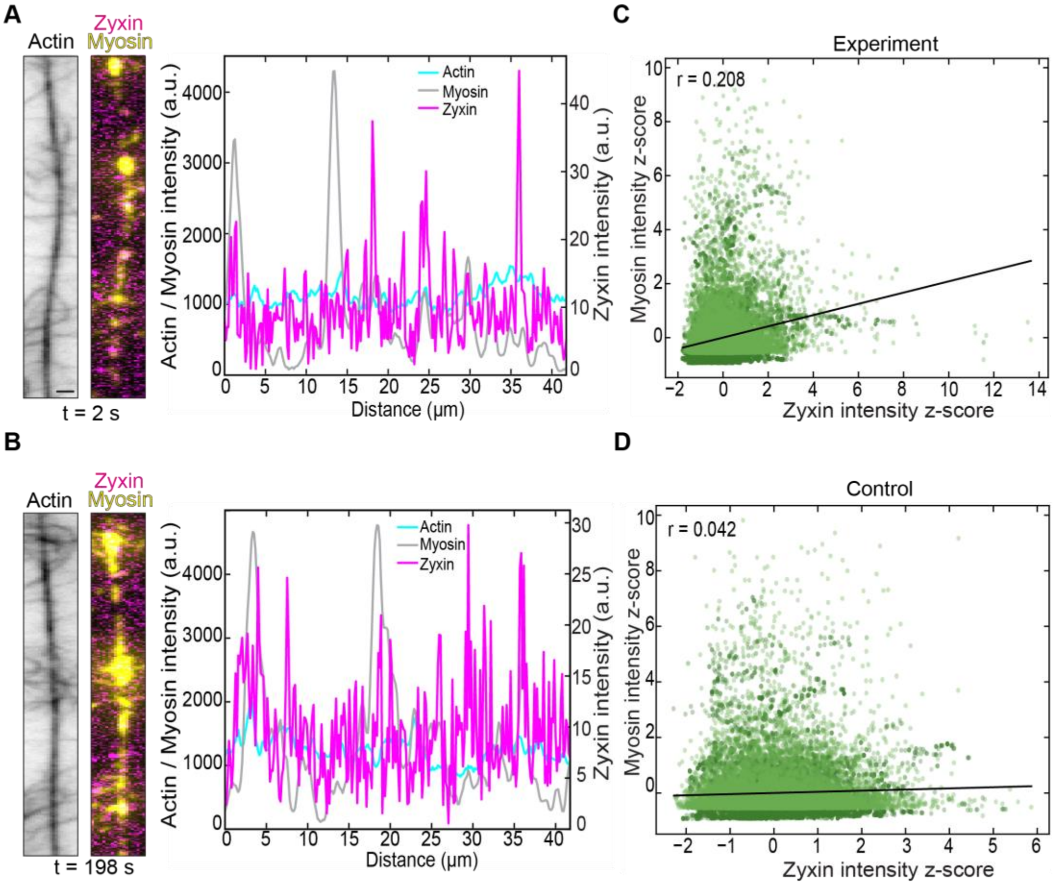

A
Actin
Zyxin
Myosin
t = 2 s
Actin / Myosin intensity (a.u.)
0 1000 2000 3000 4000
Zyxin intensity (a.u.)
0 10 20 30 40
Distance (µm)
0 5 10 15 20 25 30 35 40
Actin
Myosin
Zyxin
B
Actin
Zyxin
Myosin
t = 198 s
Actin / Myosin intensity (a.u.)
0 1000 2000 3000 4000
Zyxin intensity (a.u.)
0 5 10 15 20 25 30
Distance (µm)
0 5 10 15 20 25 30 35 40
Actin
Myosin
Zyxin
C
Experiment
r = 0.208
Myosin intensity z-score
0 2 4 6 8 10
Zyxin intensity z-score
−2 0 2 4 6 8 10 12 14
D
Control
r = 0.042
Myosin intensity z-score
0 2 4 6 8 10
Zyxin intensity z-score
−2 −1 0 1 2 3 4 5 6


9

**Figure S2 (related to Figure 1)**

(A) Actin and merged zyxin and myosin channels (left) showing an actomyosin bundle at t = 2 s along with the distribution of intensities of the different channels along the bundle (right). Scale bar, 2 µm.

(B) Actin and merged zyxin and myosin channels (left) showing an actomyosin bundle at t = 198 s along with the distribution of intensities of the different channels along the bundle (right).

(C) Scatterplot showing the myosin and zyxin intensity z-scores along actomyosin bundles (Pearson correlation coefficient = 0.208). (n = 2 bundles, N = 2).

(D) Scatterplot showing the flipped myosin control and zyxin intensity z-scores for 2 actomyosin bundles (Pearson correlation coefficient = 0.042). (n = 2 bundles, N = 2).

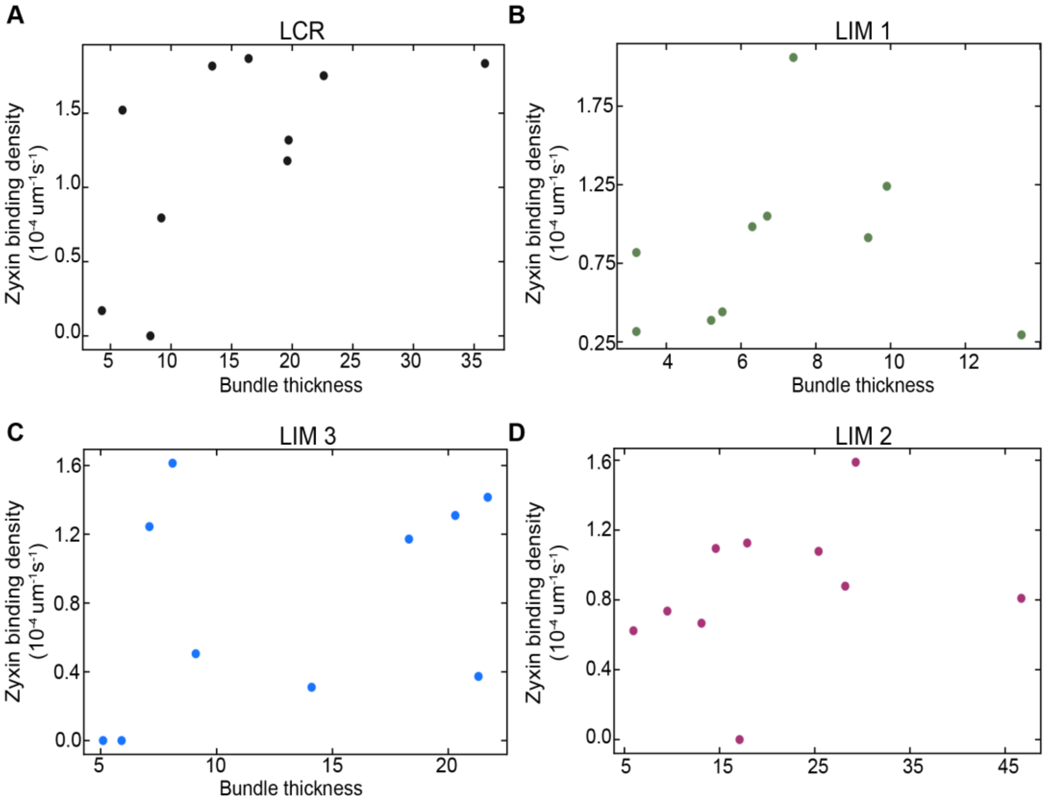

A
LCR
Zyxin binding density
($10^{-4}$ $um^{-1}s^{-1}$)
1.5
1.0
0.5
0.0
5 10 15 20 25 30 35
Bundle thickness
B
LIM 1
Zyxin binding density
($10^{-4}$ $um^{-1}s^{-1}$)
1.75
1.25
0.75
0.25
4 6 8 10 12
Bundle thickness
C
LIM 3
Zyxin binding density
($10^{-4}$ $um^{-1}s^{-1}$)
1.6
1.2
0.8
0.4
0.0
5 10 15 20
Bundle thickness
D
LIM 2
Zyxin binding density
($10^{-4}$ $um^{-1}s^{-1}$)
1.6
1.2
0.8
0.4
0.0
5 15 25 35 45


20

**Figure S3 (related to Figure 4)**

(A) Scatterplot showing the zyxin binding densities against actomyosin bundle thickness for zyxin LCR ($n \geq 10$ bundles).

(B) Scatterplot showing the zyxin binding densities against actomyosin bundle thickness for zyxin LIM 1 ($n \geq 10$ bundles).

(C) Scatterplot showing the zyxin binding densities against actomyosin bundle thickness for zyxin LIM 2 ($n \geq 10$ bundles).

(D) Scatterplot showing the zyxin binding densities against actomyosin bundle thickness for zyxin LIM 3 ($n \geq 10$ bundles).

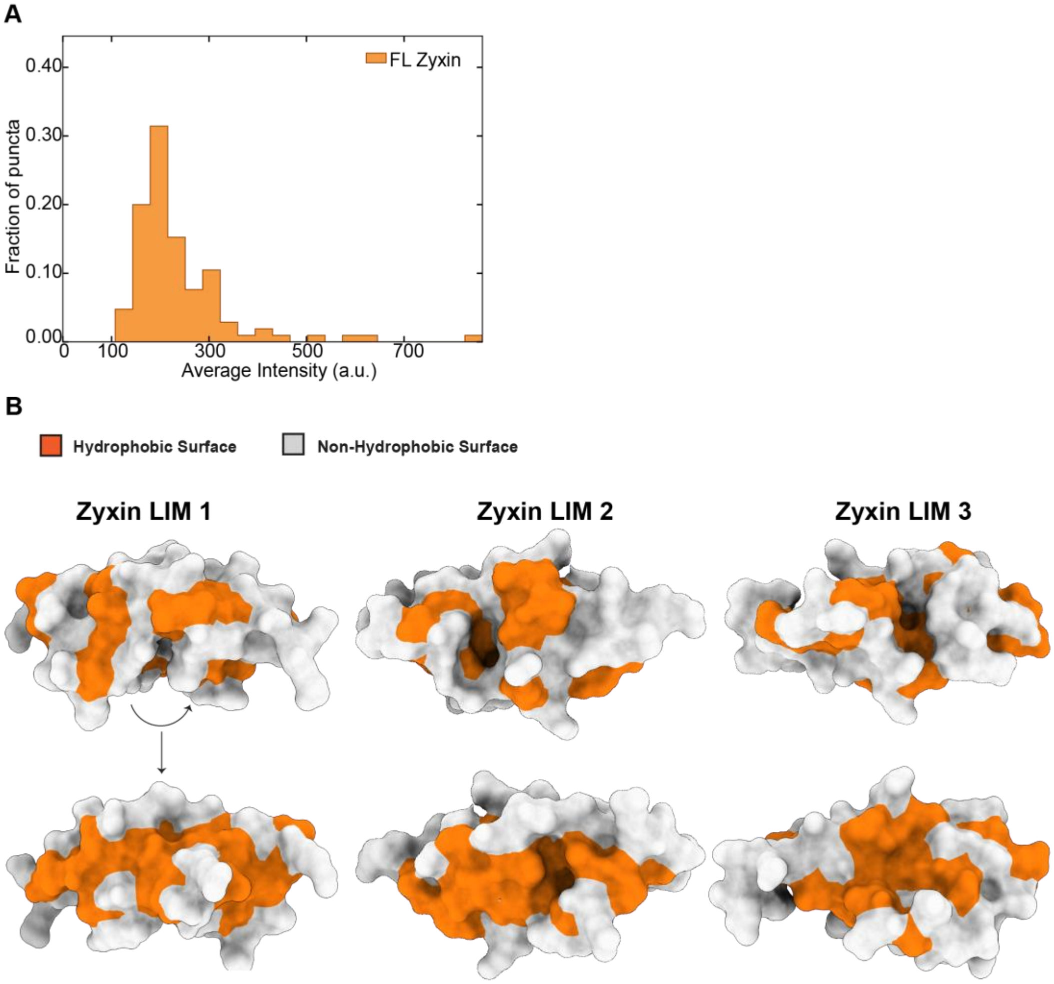

A
FL Zyxin
Fraction of puncta
0.40
0.30
0.20
0.10
0.00
0
100
300
500
700
Average Intensity (a.u.)
B
Hydrophobic Surface
Non-Hydrophobic Surface
Zyxin LIM 1
Zyxin LIM 2
Zyxin LIM 3


34

**Figure S4 (related to Figure 4)**

(A) Histogram showing the distributions of the average intensities of full length zyxin (n = 2 fields of view, N = 2 for each construct).

(B) Surface representations of AlphaFold 3 predictions of zyxin LIM 1, zyxin LIM 2 and zyxin LIM 3 monomers at two different angles. The surface representation paints all hydrophobic residues in orange and all non-hydrophobic residues in grey.

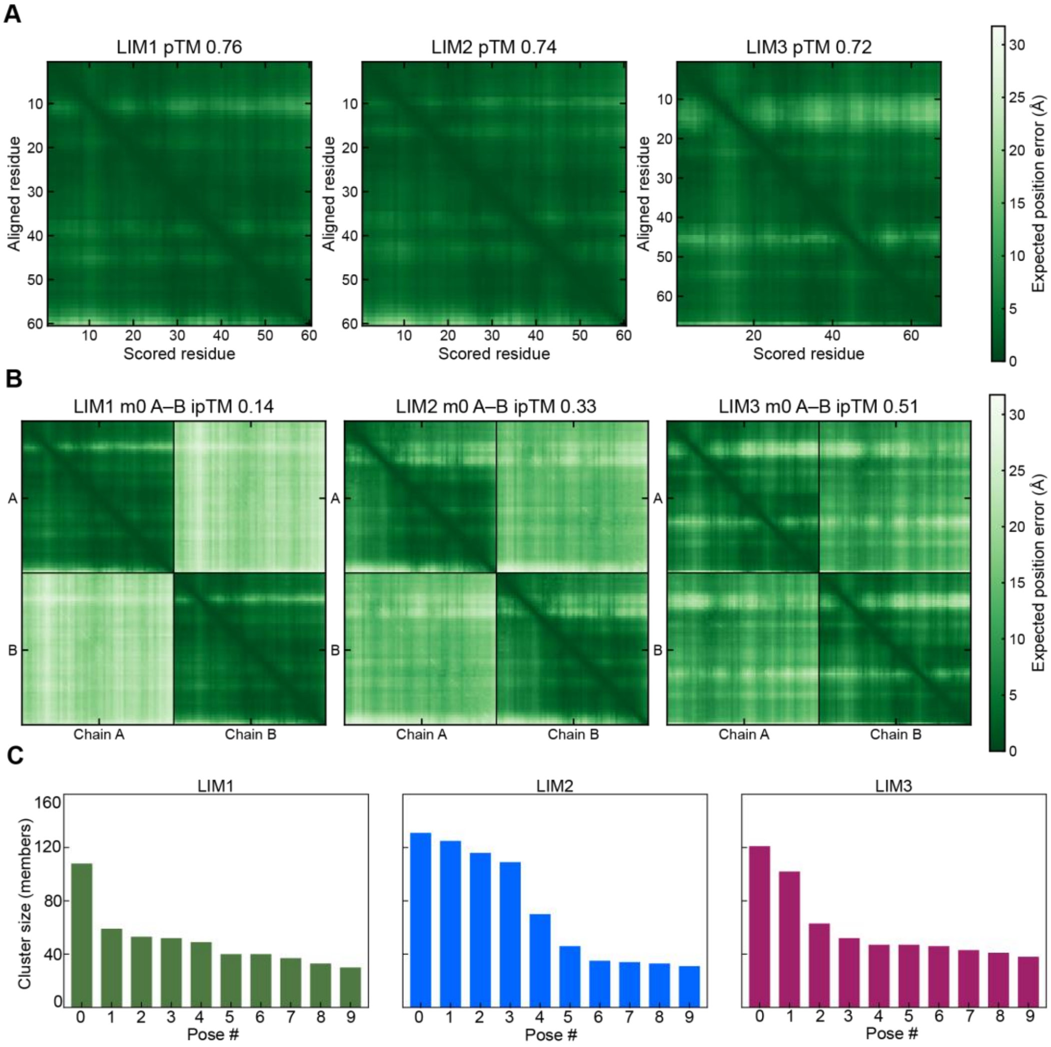

A
LIM1 pTM 0.76
LIM2 pTM 0.74
LIM3 pTM 0.72
Aligned residue
10 20 30 40 50 60
Scored residue
10 20 30 40 50 60
Aligned residue
10 20 30 40 50 60
Scored residue
10 20 30 40 50 60
Aligned residue
10 20 30 40 50 60
Scored residue
20 40 60
Expected position error (Å)
0 5 10 15 20 25 30
B
LIM1 m0 A–B ipTM 0.14
LIM2 m0 A–B ipTM 0.33
LIM3 m0 A–B ipTM 0.51
A
B
Chain A
Chain B
A
B
Chain A
Chain B
A
B
Chain A
Chain B
Expected position error (Å)
0 5 10 15 20 25 30
C
LIM1
LIM2
LIM3
Cluster size (members)
0 40 80 120 160
0 1 2 3 4 5 6 7 8 9
Pose #
0 1 2 3 4 5 6 7 8 9
Pose #
0 1 2 3 4 5 6 7 8 9
Pose #


42

**Figure S5 (related to Figure 4)**

(A) Predicted template modeling (pTM) plots for LIM 1, LIM 2, LIM 3 monomer predictions from AlphaFold3.

(B) Predicted aligned error (PAE) plots for LIM 1, LIM 2 and LIM 3 homodimer predictions from AlphaFold 3.

(C) Histogram of cluster sizes of LIM 1, LIM 2, LIM 3 homodimer predictions from ClusPro

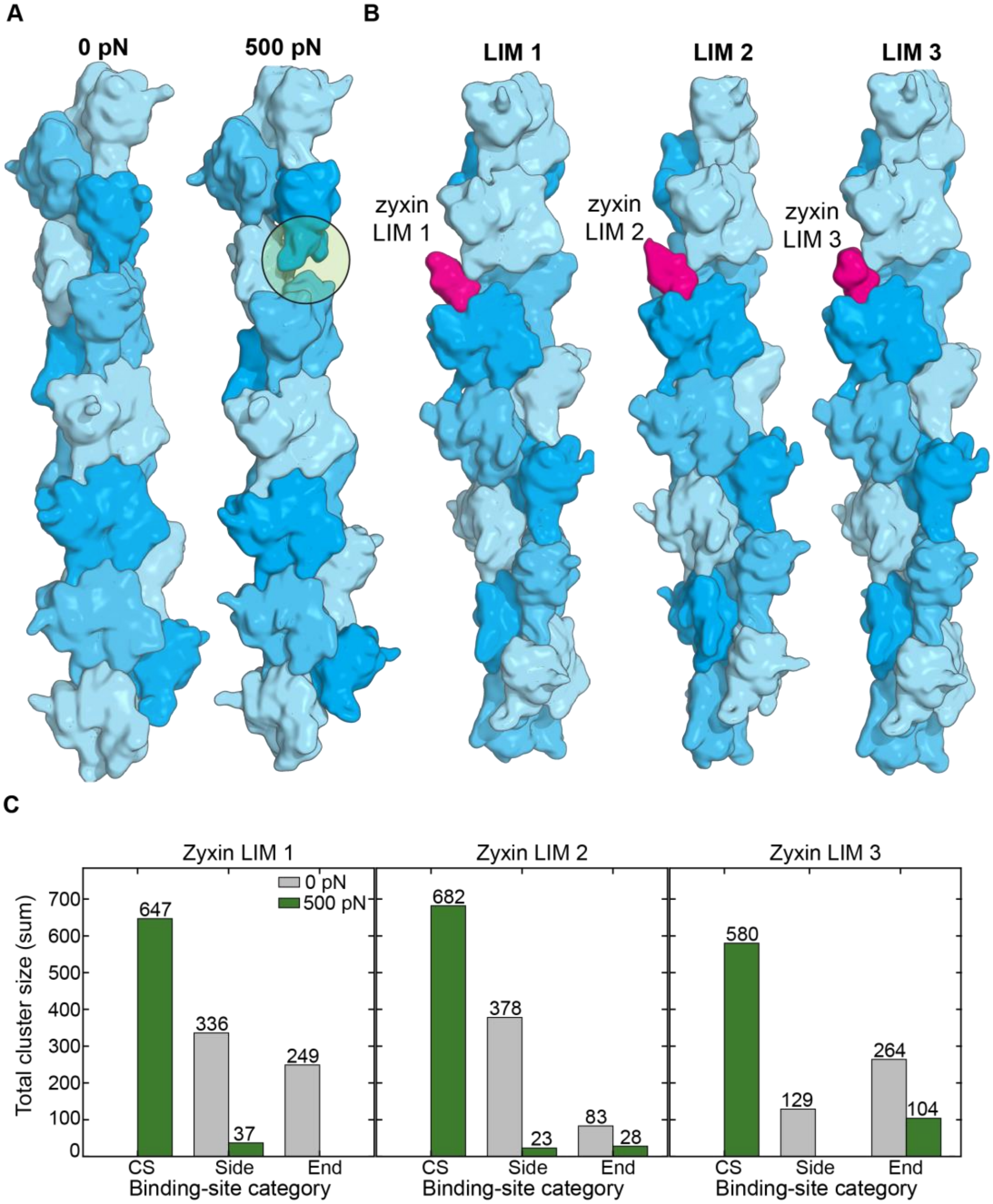

A
0 pN
500 pN
B
LIM 1
LIM 2
LIM 3
zyxin LIM 1
zyxin LIM 2
zyxin LIM 3
C
Total cluster size (sum)
700
600
500
400
300
200
100
0
Zyxin LIM 1
0 pN
500 pN
647
336
37
249
CS
Side
End
Binding-site category
Zyxin LIM 2
682
378
23
83
28
CS
Side
End
Binding-site category
Zyxin LIM 3
580
129
264
104
CS
Side
End
Binding-site category

**Figure S6 (related to Figure 4)**

(A) (left) Actin 13-mer structure under 0 pN of force. (right) Actin 13-mer with a crack site (CS, green circle) when subjected to 500 pN of pulling force.

(B) Surface renditions of ClusPro outputs of the docked predictions of zyxin LIM 1, LIM 2 and LIM 3 at the crack site (CS) of the 13-mer.

(C) Barcharts quantifying the total cluster sizes across ClusPro predictions of zyxin LIM 1, LIM 2 and LIM 3 that docked to the Crack Site (CS), the Side and the End of the actin 13-mer for F-actin at 0 pN and 500 pN. n = 10 poses.

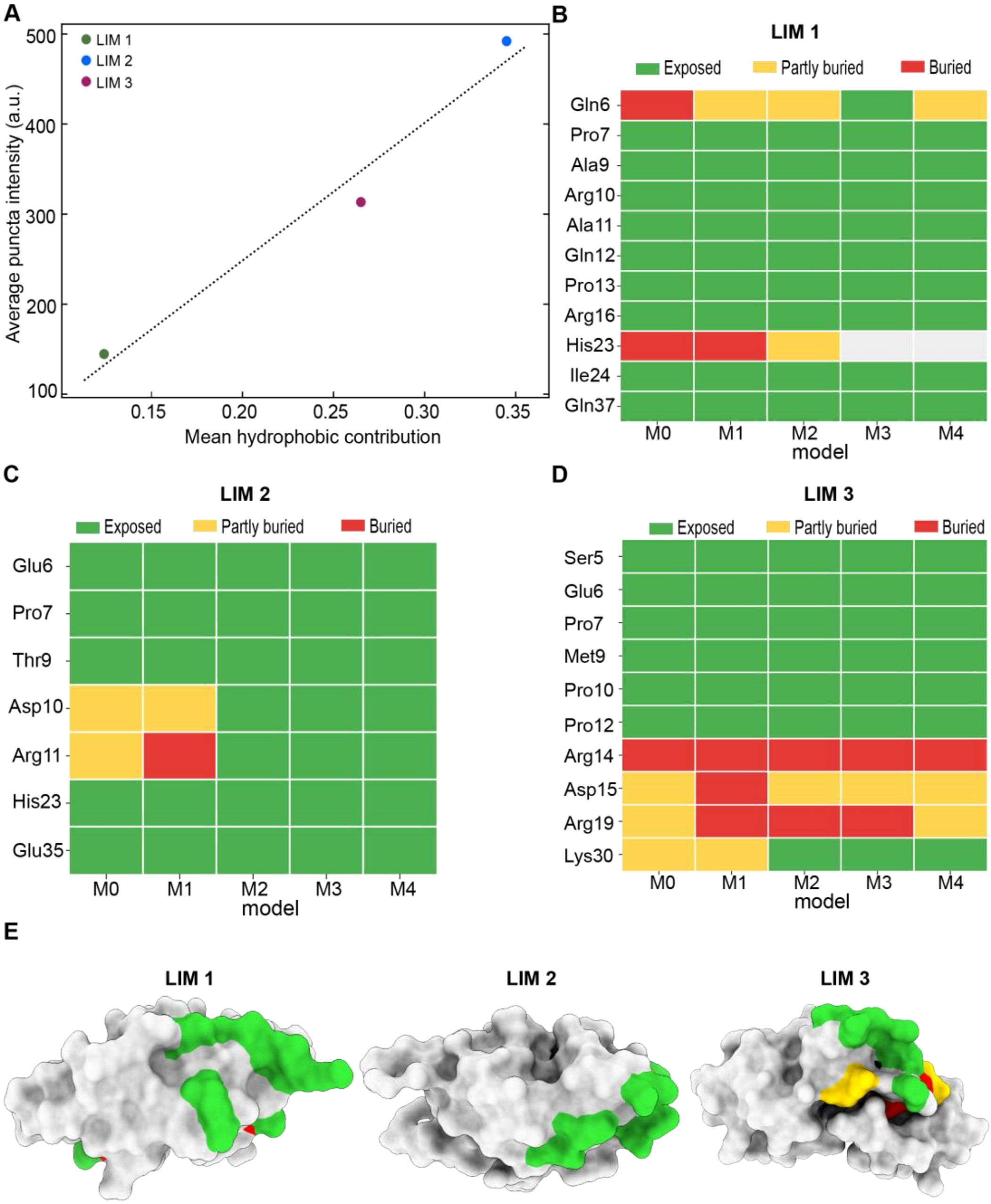

A
LIM 1
LIM 2
LIM 3
Average puncta intensity (a.u.)
500
400
300
200
100
0.15
0.20
0.25
0.30
0.35
Mean hydrophobic contribution
B
LIM 1
Exposed
Partly buried
Buried
Gln6
Pro7
Ala9
Arg10
Ala11
Gln12
Pro13
Arg16
His23
Ile24
Gln37
M0
M1
M2
M3
M4
model
C
LIM 2
Exposed
Partly buried
Buried
Glu6
Pro7
Thr9
Asp10
Arg11
His23
Glu35
M0
M1
M2
M3
M4
model
D
LIM 3
Exposed
Partly buried
Buried
Ser5
Glu6
Pro7
Met9
Pro10
Pro12
Arg14
Asp15
Arg19
Lys30
M0
M1
M2
M3
M4
model
E
LIM 1
LIM 2
LIM 3

**Figure S7 (related to Figure 4)**

(A) Scatterplot of mean brightness of zyxin LIM 1, LIM 2 and LIM 3 puncta against the mean hydrophobic contribution factor (from AlphaFold 3 and ClusPro predictions) of LIM 1, LIM 2 and LIM 3 dimers.

(B) Table showing the most frequent amino acids on zyxin LIM 1 that interact with actin monomers at strained F-actin the crack site. For each predicted AlphaFold3 LIM1 homodimer model (M0, M1, M2, M3, M4) the exposure state of the amino acid was tabulated (green - exposed, partially buried - yellow, buried - red).

(C) Table showing the most frequent amino acids on zyxin LIM 2 that interact with actin monomers at strained F-actin the crack site. For each predicted AlphaFold3 LIM2 homodimer model (M0, M1, M2, M3, M4) the exposure state of the amino acid was tabulated (green - exposed, partially buried - yellow, buried - red).

(D) Table showing the most frequent amino acids on zyxin LIM 3 that interact with actin monomers at strained F-actin the crack site. For each predicted AlphaFold3 LIM3 homodimer model (M0, M1, M2, M3, M4) the exposure state of the amino acid was tabulated (green - exposed, partially buried - yellow, buried - red).

(E) Surface representations of predicted LIM 1, LIM 2 and LIM 3 dimers with putative actin-interacting amino acids colored according to their exposed surface area (green – fully exposed, yellow – partly exposed, red - buried)

### SUPPLEMENTAL VIDEO TITLES AND LEGENDS

#### Video S1 (related to Figure 1)

TIRF microscopy timelapse showing F-actin and full length zyxin before (‘F-actin Bundle’) and after (‘Actomyosin Bundle’) myosin flow. For each condition, the F-actin channel (leftmost), zyxin channel (middle, left), kymograph of zyxin channel along the F-actin bundle position (middle, right) and the merged channels of F-actin (cyan) and zyxin (magenta, rightmost) are shown.

#### Video S2 (related to Figure 1)

TIRF microscopy timelapse of an enlarged area along the actomyosin bundle showing the F-actin channel (left), full length zyxin channel (middle) and merged channels (right; actin - cyan, zyxin - magenta).

#### Video S3 (related to Figure 4A, i)

TIRF microscopy timelapse showing F-actin and zyxin LCR before (‘F-actin Bundle’) and after (‘Actomyosin Bundle’) myosin flow. For each condition, the F-actin channel (leftmost), zyxin LCR channel (middle, left), kymograph of the zyxin LCR channel along the F-actin bundle position (middle, right) and the merged channels of F-actin (cyan) and zyxin LCR (magenta, rightmost) are shown.

#### Video S4 (related to Figure 4A, ii)

TIRF microscopy timelapse showing F-actin and zyxin LIM 1 before (‘F-actin Bundle’) and after (‘Actomyosin Bundle’) myosin flow. For each condition, the F-actin channel (leftmost), zyxin LIM 1 channel (middle, left), kymograph of zyxin LIM 1 channel along the F-actin bundle position (middle, right) and the merged channels of F-actin (cyan) and zyxin LIM 1 (magenta, rightmost) are shown.

#### Video S5 (related to Figure 4A, iii)

TIRF microscopy timelapse showing F-actin and zyxin LIM 2 before (‘F-actin Bundle’) and after (‘Actomyosin Bundle’) myosin flow. For each condition, the F-actin channel (leftmost), zyxin LIM 2 channel (middle, left), kymograph of zyxin LIM 2 channel along the F-actin bundle position (middle, right) and the merged channels of F-actin (cyan) and zyxin LIM 2 (magenta, rightmost) are shown.

#### Video S6 (related to Figure 4A, iv)

TIRF microscopy timelapse showing F-actin and zyxin LIM 3 before (‘F-actin Bundle’) and after (‘Actomyosin Bundle’) myosin flow. For each condition, the F-actin channel (leftmost), zyxin LIM 3 channel (middle, left), kymograph of zyxin LIM 2 channel along the F-actin bundle position (middle, right) and the merged channels of F-actin (cyan) and zyxin LIM 3 (magenta, rightmost) are shown.
